# Three-year doctoral training in practice: midterm experiences from the iCANDOC doctoral education pilot at the University of Helsinki

**DOI:** 10.64898/2026.12.03.771059

**Authors:** Piia-Riitta Karhemo, Mila Hyytinen, Mariike L. Kuijjer

## Abstract

The iCANDOC doctoral education pilot at the University of Helsinki aims to support doctoral researchers in submitting their thesis for pre-examination within a three-year funding period. We conducted a midterm survey to evaluate progress toward this goal and to assess academic support, intersectoral mobility through secondments, and experiences within the program. Eighty of 121 doctoral researchers responded to the survey (66%). More than half reported at least minor delays, and 41% did not expect to submit their thesis for pre-examination within the following 18 months. Completion of study credits was generally on track, with 91% of doctoral researchers having completed at least half of the required credits, suggesting that delays were mainly related to progress in the research projects. As expected, publication progress was positively associated with self-reported progress. Factors reported to facilitate progress included early access to resources, prior methodological experience, and a clear research plan, while commonly self-reported reasons for delays included technical or external problems and challenges with data, materials, and methods. Most respondents (84%) reported positive supervision experiences. Overall experience in the program was positively associated with several measures of progress and academic support. Secondments were generally viewed positively, but 57% (32/56) of originally planned secondments were no longer expected to take place, most often due to time constraints. These findings suggest that implementing a three-year doctoral model in biomedical research requires careful project planning and early access to the resources needed for the project. At the same time, progress can be affected by factors outside the doctoral researcher’s control.

## Introduction

### Background

In 2024, the Finnish Government launched a national doctoral education pilot as part of broader efforts to strengthen Finland’s research, development and innovation (RDI) ecosystem, increase the number of doctoral graduates, and support the country’s ambition to raise R&D expenditure to 4% of GDP by 2030. The initiative funded the recruitment of 1,000 doctoral researchers and is piloting accelerated doctoral training models aimed at degree completion within a three-year funded period while promoting interdisciplinary collaboration, cross-sector mobility, and diverse career paths. The implementation was carried out through competitive national calls for university consortia in strategically important research areas [1].

Concurrently, the University of Helsinki updated its doctoral training and thesis guidelines to support focused and timely completion of doctoral studies. Doctoral theses can be completed as an article-based dissertation or as a monograph, the required scope determined by the quality, significance and extent of the work, the publication venue and the independent contribution of the doctoral researcher [2].

The University of Helsinki coordinates the national Doctoral Education Pilot in Precision Cancer Medicine (iCANDOC), the largest doctoral education pilot (152 positions) funded by the Finnish Ministry of Education and Culture. Building on the iCAN Digital Precision Cancer Medicine Flagship [3], iCANDOC addresses the growing need for experts in precision cancer medicine across academia, healthcare, and industry. The program develops and evaluates a training model that supports interdisciplinary collaboration, researcher mobility, diverse career pathways, high-quality doctoral supervision, and timely degree completion within a three-year funding period. At the University of Helsinki, iCANDOC attracted 534 applications for 122 positions across the Spring and Fall 2024 recruitment rounds, demonstrating strong demand for doctoral training in the field [4].

To facilitate progress toward these goals, each doctoral researcher is supported by (an) expert supervisor(s) and a follow-up committee (“thesis committee”) that regularly monitors project advancement and assesses readiness for thesis pre-examination. In addition, dedicated postdoctoral experts provide project management support, contribute to mentoring and training activities, and facilitate the progression of doctoral research projects.

To evaluate the progress of the doctoral researchers and identify areas in which additional support may be needed, a survey was conducted around the midterm of the program among iCANDOC doctoral researchers from the University of Helsinki. The survey assessed the doctoral researchers’ progress toward submitting their thesis for pre-examination, collected information on academic guidance and support, and on activities and experiences within the iCANDOC pilot.

### Survey design

The midterm survey was designed by iCANDOC staff and the iCANDOC Working Group and was conducted as an electronic survey among iCANDOC doctoral researchers at the University of Helsinki. The survey was conducted without identifiers and allowed only one response per doctoral researcher.

#### Timing of the survey

At the time of the opening of the survey, the iCANDOC pilot at the University of Helsinki included a total of 121 doctoral researchers, who had entered the pilot in two batches, referred to hereafter as cohort 1 and cohort 2. Cohort 1 comprised 61 doctoral researchers who had started their positions in the fall semester of 2024, while cohort 2 comprised 60 doctoral researchers who had started in the spring semester of 2025. An overview of starting dates of all 121 doctoral researchers to whom the survey was open is shown in Supplementary Figure S1. To ensure evaluation around the midpoint of the three-year funding period, the survey was conducted separately for the two cohorts of doctoral researchers. For cohort 1, the survey was open from 18 February to 8 March 2026, while for cohort 2, it was open from 31 August to 16 September 2026.

#### General overview of survey questions

The survey consisted of a total of 32 questions, covering topics such as progress toward submission of the thesis for pre-examination, completion of credits, publications, factors supporting or hindering progress, supervision practices and experiences, frequency and experience of thesis committee meetings, use of and need for support from postdoctoral fellows from the iCANPOD program (a postdoctoral program linked to iCANDOC), plans for intersectoral mobility in the form of secondments, and overall experiences in the pilot. The survey also provided doctoral researchers with an opportunity to describe their experiences, challenges, and support needs in their own words. The questionnaire contained a combination of single- and multiple-choice questions, five-point Likert-scale questions, and open-text questions. The complete questionnaire is provided as Supplementary File 1.

## Results

### Response rate

We received 41 responses from cohort 1 and 39 from cohort 2. The overall response rate to the survey was therefore 66% (80/121).

### Progress toward completion of the doctoral thesis

Progress toward completion of the doctoral thesis for pre-examination was evaluated through self-assessment, as well as with questions that quantified the completion of credits and published or submitted work to be included in the thesis. Doctoral researchers were also asked which factors were contributing to faster or slower progress. These topics are discussed individually below.

#### Self-assessment of progress

We asked the doctoral researchers how they would describe the progress toward submitting their thesis for pre-examination within the three-year timeframe of the pilot. In addition, we asked them to indicate the expected timeframe for submitting their thesis for pre-examination. The answers to these questions are presented together in Figure 1.

**Figure 1:**
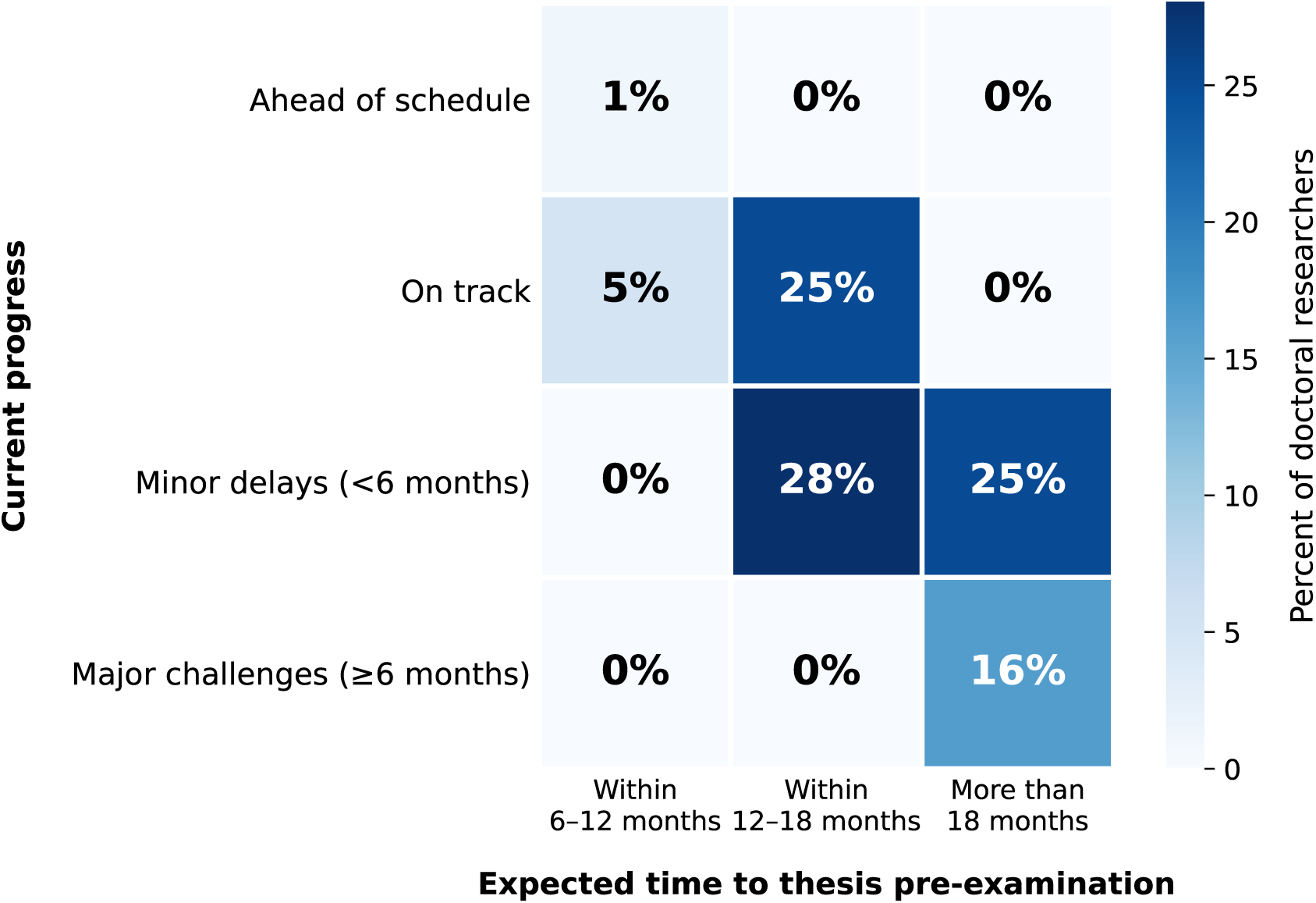
Self-reported progress at approximate midterm and the expected time to thesis submission for pre-examination from the time the survey was taken.

Overall, we observe that a substantial proportion of respondents is experiencing delays. Only one percent (corresponding to one doctoral researcher) responded that they were ahead of schedule, and expected to submit their thesis within the next 6-12 months. Thirty percent reported being on track, with an expected time to submit their thesis for pre-examination within 18 months. Of note, a subset of these expected to submit their thesis for pre-examination within 6-12 months, which contradicted the definition of being “ahead” versus “on-track” provided in the questionnaire. Over half of respondents were experiencing minor delays (under six months). Half of this group still expected to submit their thesis within the coming 12-18 months. For the majority of respondents, the midterm survey was held approximately 1-2 months after their actual midterm. This number therefore likely reflects delays of only a few months. The remaining half of this group expected to need more than 18 months to submit their thesis, reflecting somewhat longer delays. Finally, approximately one in six respondents experienced major challenges that were delaying their progress significantly, with expected delays of over 6 months. The 41% of respondents who did not expect to submit their thesis for pre-examination within 18 months were also asked whether they had concerns about continued salary funding. Of these respondents, 97% expressed such concerns.

#### Credits

Progress with doctoral studies was assessed by asking respondents to indicate the proportion of required study credits they had completed at the time of the survey. The answers to this question are shown in Figure 2.

**Figure 2:**
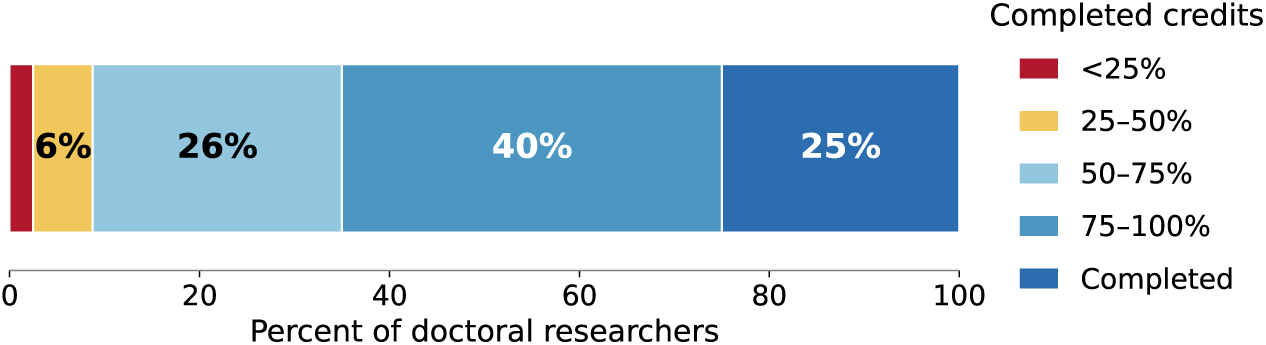
Stacked bar chart showing groups of respondents according to the percentage of credits completed toward graduation (colors). Percentages shown within the bars indicate the proportion of respondents in each group and are shown for groups comprising *>* 5% of respondents.

As can be seen, the overwhelming majority (91%) of respondents had completed at least half of the required credits at the time of the survey—the majority of these had completed at least 75% of credits. Given that doctoral researchers were approximately halfway through their doctoral contracts, this suggests that most were on track or ahead with completing their required coursework. Thus, we do not see any major obstacles or need for support on this front.

#### Publications

Publication-related questions quantified the number of works that respondents indicated would be included in their thesis, distinguishing between original scientific studies and other outputs, first/co-first- and co-authorship, and publication status (published in a peer-reviewed journal versus submitted or available as a preprint).

We aggregated these results by assigning each doctoral researcher to the “highest” level of thesis-relevant publication progress reached in terms of author contribution and submission status. We defined these ordinal groups as follows: original scientific studies, with published first/co-first-author work ranked highest, followed by submitted or preprint first/co-first-author work, and then co-authored works (any publication status), other thesis-related works that are not original scientific studies (idem), such as reviews, and no publications or submissions yet (Figure 3).

**Figure 3:**
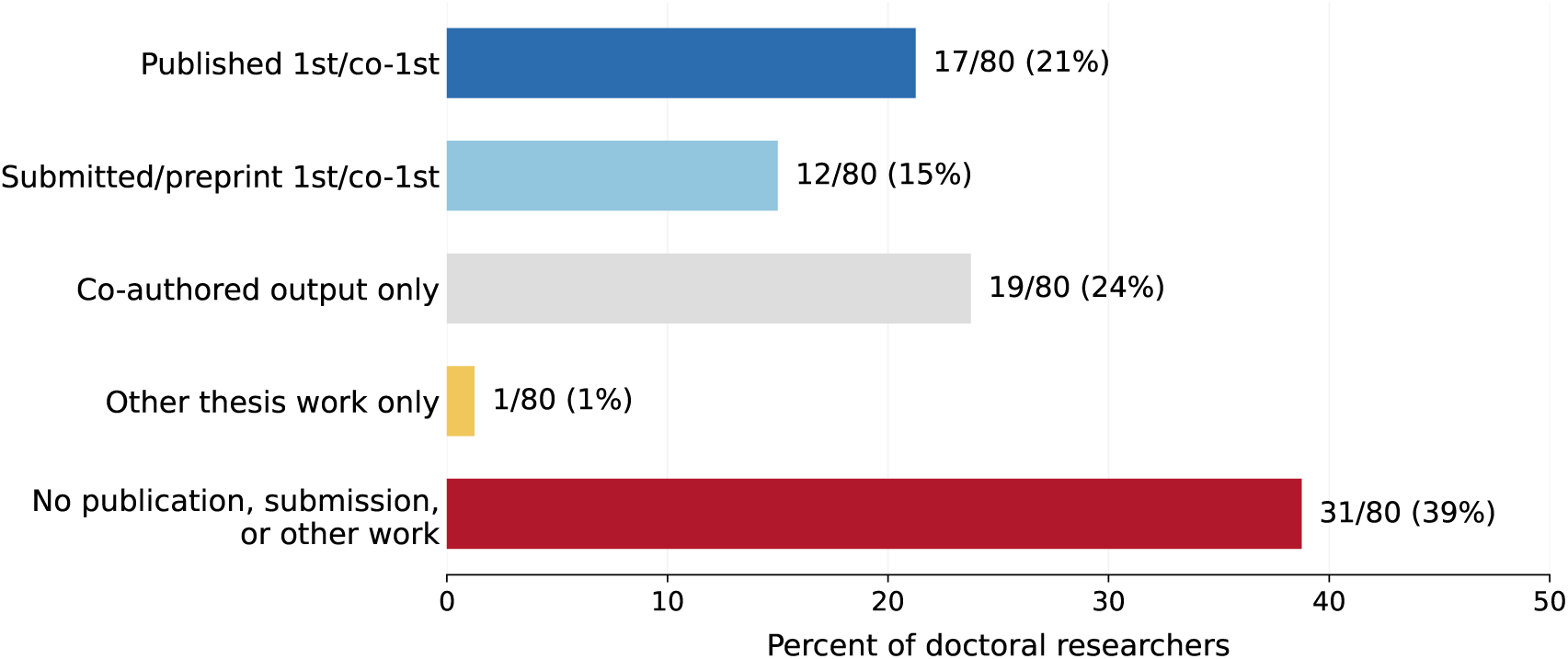
Bar chart including information on the number and percentage of respondents in categories reflecting their “highest” level of publication achieved.

As can be seen, approximately a third of all respondents had already published or submitted a first or co-first author work that will be included in the thesis, which likely significantly contributes to their progress. On the other hand, the largest group of respondents did not yet have any publication or submitted work to be included in the thesis. Twenty-six out of the 31 doctoral researchers in this group reported delays, compared with 29/49 of other respondents, indicating a 3.6-fold higher odds of reporting delays in this group (Fisher’s exact *p* = 0.0262). A more granular overview of publication output per doctoral researcher is provided in Supplementary Figure S2. Of note, these measures do not capture manuscripts in preparation or research progress not yet reflected in manuscripts.

#### Contributing factors

Respondents were asked about factors that had contributed to faster or slower progress and about support that could help them maintain or improve their progress. Multiple selections were possible, and respondents could also provide free-text responses. Factors supporting progress were summarized among respondents who were ahead of schedule or on track, while factors contributing to delays were summarized among respondents reporting minor or major delays. The four most frequently selected factors in each group are shown in Supplementary Figure S3, together with the percentages across respondents who selected at least one predefined factor, and are described below.

Early access to resources or data, previous experience with similar methods, a clear research plan from the start, and strong supervision or research team support were all factors selected by at least half of respondents who were ahead of schedule or on track and answered this question (10/25 doctoral researchers, Supplementary Figure S3A).

Factors that contributed to delays included unexpected delays due to e.g. technical problems or external factors (72%), challenges with data collection or access to materials (64%), methodological difficulties (48%), and challenges in data analysis (36%, Supplementary Figure S3B). Importantly, 49/55 respondents who had reported delays selected at least one of these four factors, indicating that a relatively large number of doctoral researchers experienced one or multiple of these challenges. Only one respondent (2%) identified a heavy course load as a factor contributing to delays, suggesting that coursework demands were not a major contributor to delays. The number of reported challenges did not differ significantly between respondents with minor and major delays (Mann–Whitney *p* = 0.19), and none of the individual challenges was significantly associated with delay severity (Fisher’s exact tests, all *FDR >* 0.1).

Finally, when asked which types of support could help maintain or improve their progress, respondents most frequently selected methodological guidance and support with time and project management, followed by writing support and informal communication with iCANPOD postdoctoral researchers (Supplementary Figure S3C).

### Academic guidance and support

The survey evaluated academic guidance and support with questions related to supervision, thesis committee meetings, and support from postdoctoral fellows through the iCANPOD program. Figure 4 provides an overview of these three themes, together with respondents’ ratings of iCANDOC activities and their overall experience in the program (discussed in the following section).

**Figure 4:**
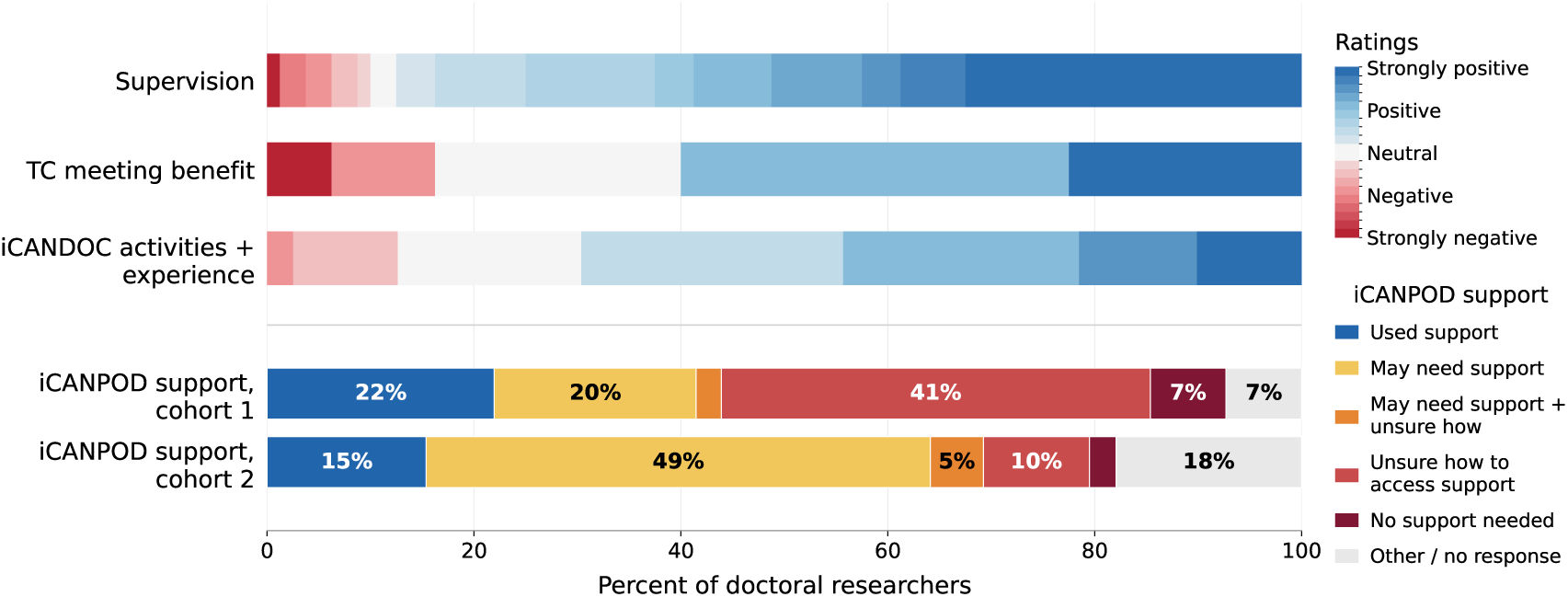
Summary of respondents’ experiences of supervision, thesis committee meetings, iCANDOC activities and overall experience in the program, and their use of support through iCANPOD. Responses within each category are shown in aggregate and are not ordered or aligned by individual doctoral researcher. iCANPOD support is shown separately for the two cohorts. TC: thesis committee.

#### Supervision

Experiences of supervision were assessed through questions on supervision frequency, quality, format, overall support, atmosphere within the research group, and the need for a change in supervision plan, together with open-text questions on support needed to improve supervision. Five Likert-scale items were used to characterize how respondents perceived different aspects of their supervision.

Supervision was conducted primarily in person for the vast majority of respondents, while a much smaller proportion reported hybrid meetings, and only one doctoral researcher met primarily online (Figure 5). The majority of respondents had received supervision in all three of the following formats: one-on-one meetings, project-specific meetings in small groups, and group meetings. A smaller fraction had two of these three meeting types, and approximately one in ten respondents only had meetings of one type. Note that we do not have information on the frequency of these meetings. Eight percent of respondents had not met with their supervisor one-on-one. Of note, one of these indicated that they had no meetings with their supervisor(s) at all.

**Figure 5:**
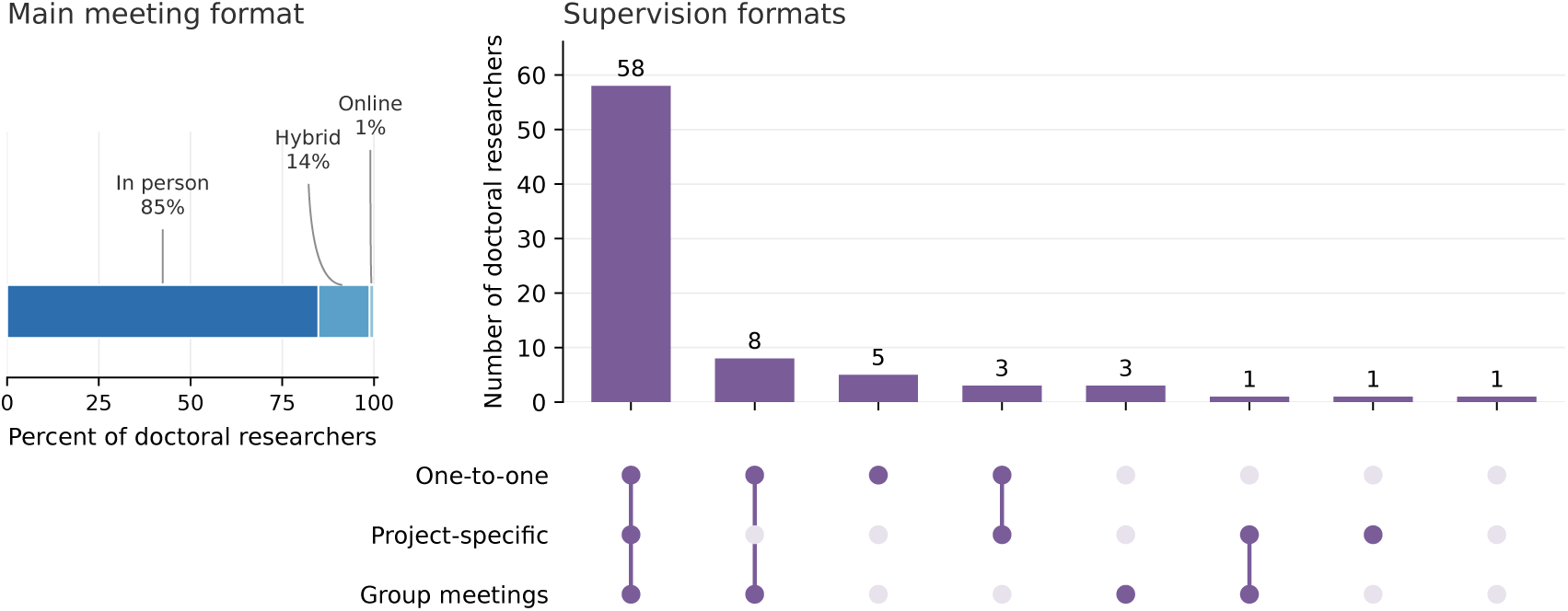
Supervision format, with the most common format (left), and an UpSet plot indicating the types of meetings per doctoral researcher (right).

Overall, 84% of respondents had on average a positive supervision experience, 6% were neutral, and 10% had on average a negative experience (see Methods, Supplementary Figure S4A and Figure 4). Respondents receiving supervision through a greater number of meeting formats tended to report more positive average supervision experiences (Spearman *ρ* = 0.23, *p* = 0.038). Likewise, respondents who received one-on-one supervision reported a more positive supervision experience than those who did not (Mann–Whitney *p* = 0.00056). These findings suggest that greater direct involvement of supervisors in the doctoral project may contribute to a more positive supervision experience. Finally, respondents who scored supervision negatively were more likely to express the need for a change in their supervision plan compared to those who scored their supervision as neutral or positive (Fisher’s exact *p* = 1.35 *×* 10*^−^*^5^, see also Supplementary Figure S4B).

#### Thesis committee meetings

Support from the thesis committee was assessed with questions related to the frequency of the meetings, respondents’ experiences of their usefulness, the clarity of related expectations, and whether doctoral researchers were aware of the guidelines that had been previously shared by iCANDOC.

Most respondents held their meetings twice a year, as recommended in the program. About a quarter held these meetings annually, while a few met with their committee less frequently (Supplementary Figure S5A). While most respondents found the meetings beneficial, substantial fractions were neutral or negative in their assessment (Figure 4). The vast majority understood what was expected of them before, during, and after the thesis committee meetings and were aware of the guidelines provided by iCANDOC (both *>* 80%, Supplementary Figure S5A). Meeting frequency was not associated with how beneficial respondents found the meetings (Spearman *ρ* = 0.09, *p* = 0.43).

#### Support from iCANPOD

iCANPOD is a postdoctoral program in precision cancer medicine associated with iCANDOC and the iCAN flagship. In addition to supporting the development and networking of postdoctoral researchers, iCANPOD contributes to supervision and research support for iCANDOC doctoral researchers. Support can be provided through supervision by iCANPOD postdoctoral researchers within the research group or through activities organized by iCANDOC such as “Call4Help,” which connects doctoral researchers with specific research questions to iCANPOD postdoctoral fellows who can provide guidance. The survey assessed whether respondents had used support provided by iCANPOD postdoctoral researchers, the type of support used, and whether respondents who had not used the support might need it in the future.

At the time of the survey, relatively few respondents had used iCANPOD support, primarily through project-specific supervision, while only a small number had used Call4Help (Supplementary Figure S6). However, a substantially larger group indicated that they might need iCANPOD support in the future (Figure 4). A substantial proportion of respondents indicated that they did not know how to reach out to iCANPOD. However, there was a clear difference between the two cohorts in awareness of and potential future use of iCANPOD. In cohort 1, 44% of respondents indicated that they did not know how to reach out to iCANPOD, compared to 15% in cohort 2. Conversely, the proportion indicating that they might need iCANPOD support in the future increased from 22% in cohort 1 to 54% in cohort 2. The differences observed in the second cohort may reflect the additional efforts made between the two survey rounds to increase awareness of iCANPOD and how doctoral researchers could access its support. Of note, we did not ask whether the iCANDOC doctoral researcher had an iCANPOD postdoctoral researcher in their group, nor whether they had contributed to the doctoral project beyond project supervision, and thus, direct support percentages may potentially be higher than what is reported here.

### Secondments and activities

#### Secondments

Secondments were encouraged from the outset of the doctoral pilot, reflecting one of the national aims of the initiative: to increase the mobility of doctoral researchers between universities, companies, research institutes, and other organizations. Applicants had been asked to describe potential plans for intersectoral mobility as part of their application to the program, although these plans were not binding and could change during the doctoral project. The questionnaire therefore assessed whether a secondment had been included in the original research plan and whether plans had subsequently changed. In addition, it assessed whether the purpose and practical arrangements were clear or agreed upon, the intended sector of the secondment, interest in information about secondment opportunities from iCANDOC staff, and respondents’ views on the potential benefits of secondments for their research and career development.

Secondment plans had changed for nearly half of the respondents. Forty percent of respondents indicated that a secondment included in their original plans would no longer take place, while only six percent had added a secondment after the start of their doctoral project. Of the remaining respondents, 30% reported that a planned secondment was taking place or would take place, while 22% had not planned and were not planning a secondment (Supplementary Figure S7A).

Two main implementation challenges were identified (Figure 6). Among the 32 respondents whose planned secondment would no longer take place, over two thirds referred to time-related constraints when explaining this change. In addition, among the respondents who were planning a secondment (n=29) and answered the question on whether arrangements had been made (n=27), half had not yet agreed on the secondment plan with their supervisor and host. While we did not include a question asking why a secondment plan had not yet been agreed and therefore do not have detailed information on this, we believe that the lack of agreed plans could potentially also reflect time constraints.

**Figure 6:**
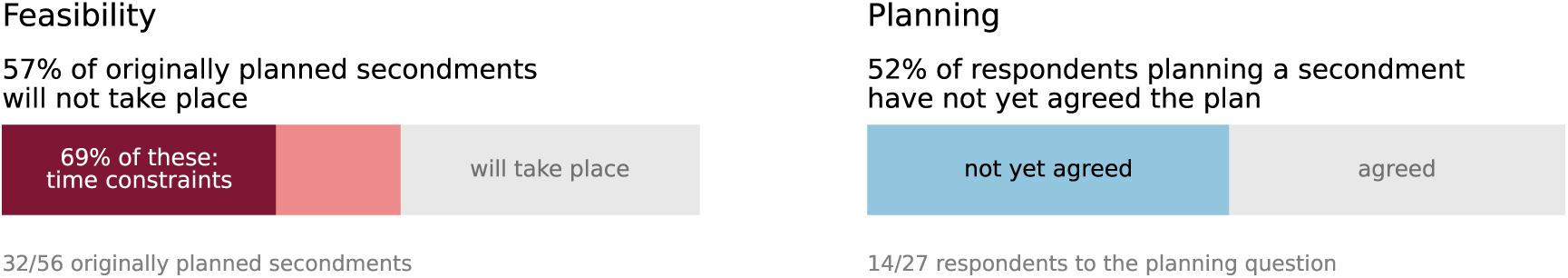
Feasibility and planning of secondments. Left, originally planned secondments that will no longer take place (red colors) and the contribution of time constraints. Right, status of agreement on secondment plans.

Despite these implementation challenges, respondents generally viewed secondments positively (Supplementary Figure S7B). Perceived benefits were assessed separately for their contribution to research or their doctoral progress and for their potential to support employment after graduation. Responses were predominantly positive for both aspects, and in particular for career perspectives. These results indicate that doctoral researchers perceive clear benefits of secondments, but the three-year timeframe leaves limited time for many to undertake them.

#### iCANDOC activities and overall experience

In addition, the questionnaire evaluated satisfaction with activities in the iCANDOC program, as well as the doctoral researcher’s overall experience as an iCANDOC doctoral researcher. Respondents were also given the opportunity to provide open feedback to iCANDOC staff, which we will discuss in more detail further below.

Ratings of the iCANDOC activities were mixed, with neutral responses forming the largest group, although positive ratings were more common than negative ratings. Overall experience as an iCANDOC doctoral researcher was rated more positively (Supplementary Figure S5B). Of note, the open-text comments indicated that some respondents did not clearly distinguish between activities organized by iCANDOC and those provided by the University of Helsinki Doctoral School, which coordinates doctoral education and the university’s participation in the national doctoral education pilot initiative. This may, to some degree, have influenced responses to the activities question.

### Cohort differences

For each of the main survey measures described in this report, we assessed whether responses differed between the two cohorts. No cohort differences were statistically significant at *FDR <* 0.05, although several showed a trend at *FDR <* 0.15.

The trends observed concerned iCANPOD support and thesis committee meeting frequency, and one-on-one supervision. As described above, the proportion of respondents who did not know how to reach out to iCANPOD had decreased with the second cohort (*FDR* = 0.108). In addition, the proportion of respondents indicating that they might need iCANPOD support in the future increased from 22% to 54% (*FDR* = 0.108). As previously discussed, this may reflect the additional efforts made between the two survey rounds to communicate the role of iCANPOD and how doctoral researchers could access its support.

We observed a trend for more frequent thesis committee meetings in cohort 1, with 85% reporting meetings every six months compared with 54% in cohort 2, while annual meetings increased from 12% to 44% (*FDR* = 0.108 for both analyses). In addition, a lower proportion of cohort 2 respondents reported receiving one-on-one supervision, compared to cohort 1 (85% vs 100%, respectively, *FDR* = 0.122). The possible reasons for these trends are unclear.

### Associations across survey measures

We next examined associations across key measures of doctoral progress, academic support, and experiences in the program (see Methods and Figure 7). We identified several significant associations (*FDR <* 0.05), which were all positive. Most significantly, apart from correlation between perceptions of iCANDOC experience and activities, self-reported progress was positively associated with the number of first/co-first-author publications. Publication output also correlated strongly with overall experience as an iCANDOC doctoral researcher. In fact, overall experience as an iCANDOC doctoral researcher was associated with the largest number of other survey measures, significantly correlating positively with all measures except the completion of credits and the perceived benefit of secondments.

**Figure 7:**
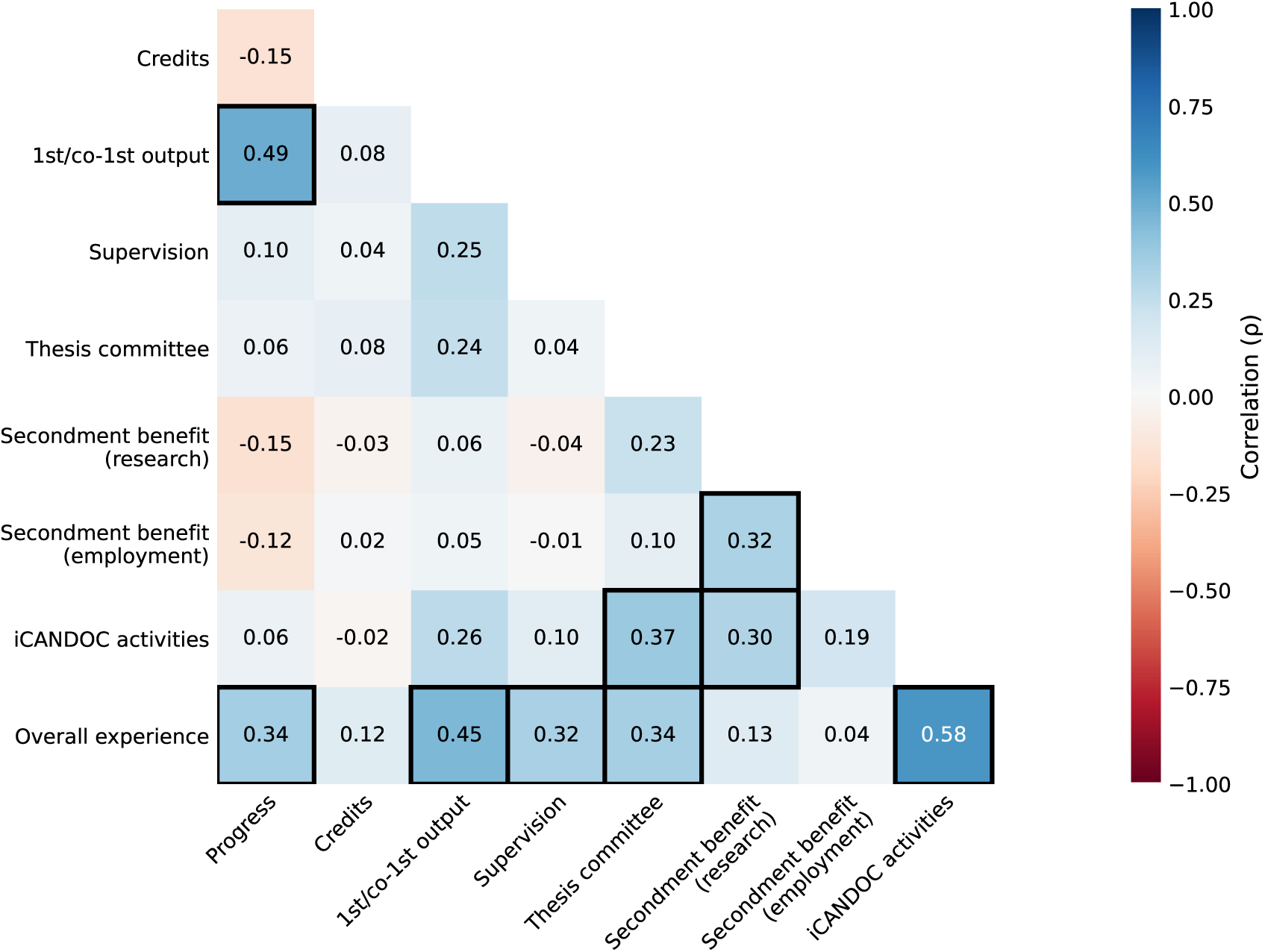
Associations across nine survey measures. Values indicate correlation coefficients. Black outlines indicate significant associations (*FDR <* 0.05). For more information, see Methods.

When the analysis was expanded to include the individual supervision and thesis committee Likert-scale items, we also identified significant positive associations between most supervision items and whether respondents understood expectations for thesis committee meetings and were aware of iCANDOC guidelines, indicating that more positive supervision experiences tended to coincide with greater clarity about the thesis committee meetings. In addition, perceived supervision quality was significantly associated with publication progress and output (Supplementary Figure S8).

We did not identify any trends (0.05 *≤ FDR <* 0.15, *rho >* 0.25) in addition to the above reported significant associations. As a sensitivity analysis, we repeated the cross-survey analyses while accounting for each respondent’s general tendency to give more positive or negative ratings (see Methods). This did not, however, change the main conclusions. While we cannot infer causality from these associations, it is reasonable to suggest that project progress, academic support, and experiences of program activities may contribute to how doctoral researchers evaluate their overall experience as an iCANDOC doctoral researcher.

### Open feedback

The survey ended with an option to give open feedback to iCANDOC staff, which was provided by 21 respondents. We summarize important themes below. Consistent with several findings throughout the survey, many doctoral researchers mentioned challenges related to the short timeframe of the pilot, which is also apparent from the wordcloud compiled from the open feedback (Figure 8).

**Figure 8:**
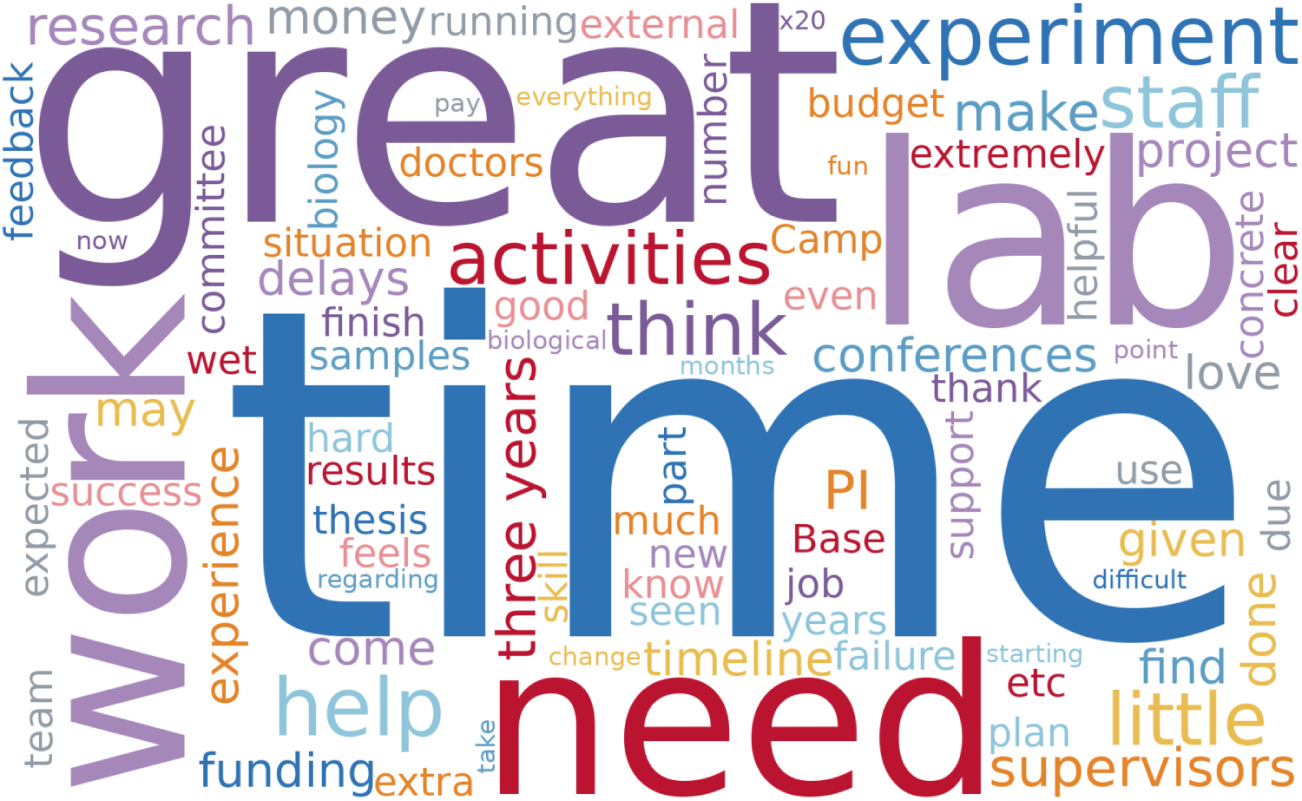
Word cloud compiled from the open feedback to iCANDOC.

#### Time and feasibility of the three-year model

Several respondents emphasized that three years is a very tight timeframe, particularly for experimental research where troubleshooting, biological variability and external dependencies can cause unavoidable delays. Some described pressure to compromise between research quality and completing within the expected timeline, which could also have implications for the acquisition of research skills important for subsequent career development.

#### Status and perception of doctoral pilot researchers

A small number of respondents described negative attitudes toward the doctoral pilot, including feeling that pilot researchers were regarded as less legitimate than other doctoral researchers. These comments suggest that the wider perception of the pilot within the academic community may affect the experience of some doctoral researchers.

#### Equity of funding and employment conditions

Respondents raised concerns about differences in how the allocated research funding serves different types of projects, particularly wet- versus dry-lab research, as well as concerns regarding differences in salary levels, salary progression, and related communication.

#### Positive views of iCANDOC support coexist with criticism of the pilot structure

It was encouraging to see that several respondents explicitly expressed appreciation for the support provided by iCANDOC, even when they were critical of aspects of the doctoral pilot model. Positive comments referred to communication, activities, and support from the coordination team, while concerns focused mainly on the three-year timeline of the doctoral pilot model.

## Discussion

The iCANDOC midterm survey indicates that completing a doctoral project within the three-year funding period is challenging for a substantial proportion of iCANDOC doctoral researchers. More than half of respondents reported at least minor delays, and 41% did not expect to submit their thesis for pre-examination within the following 18 months. Most respondents had completed a large proportion of the required credits, suggesting that delays were mainly related to progress in the research projects rather than coursework. Publication progress was associated with self-reported progress, lending confidence to the self-reported progress measure. With funding limited to three years, delays also raise concerns about continued salary funding, as reported by nearly all respondents who expected to need more than 18 months to submit their thesis.

The reported reasons for progress and delay could provide an indication of what may help make a three-year doctoral model feasible. Factors reported by doctoral researchers who were ahead of schedule or on track emphasize the importance of having a well-planned and well-supported project from the start. This suggests that full implementation of a three-year doctoral model may require changes in how doctoral projects are planned and initiated. Projects should be carefully defined before recruitment, with the necessary data, materials, and methodological expertise are available from the start. Care should also be taken to ensure that completing doctoral projects within three years does not come at the expense of research quality, a concern raised by respondents in their open feedback. On the other hand, both the reported reasons for delay and the open feedback in the survey made clear that progress is often influenced by factors outside the doctoral researcher’s control, even when other conditions for successful progress are in place.

The survey results also indicate that a limited timeframe for doctoral training affects activities beyond the research project itself. Secondments were generally viewed positively, particularly in relation to career development, but many originally planned secondments were no longer expected to take place, with time constraints given as the major reason. This suggests that including substantial mobility within an already tight three-year doctoral project may not be realistic for most projects. If secondments are to become an important aim for doctoral training beyond the pilot, they may need to be planned early and integrated closely with the research project, and/or might require extra time. Previous studies in Finland found that transferable skills and professional networks were important for doctoral career development, while time to degree was not a major determinant of subsequent employment [5, 6]. Together with our findings, this suggests that allowing sufficient time for career-development activities may be important even when designing shorter doctoral training models.

Overall, our findings are consistent with the national interim evaluation of the doctoral education pilots, which also reported positive supervision experiences and career prospects among iCANDOC doctoral researchers, while identifying research timelines and career-related guidance as areas of challenge [7].

An important strength of the survey was its anonymous design, which may have encouraged open reporting of challenges and negative experiences. However, several limitations should be considered when interpreting these results. Because the survey was anonymous, responses could not be linked to administrative records or other objective measures of research progress. The survey relied on self-reported measures, and some inconsistencies between related responses suggest that questions may not always have been interpreted as intended, potentially introducing measurement error. The response rate was 66%, and non-respondents may have had different experiences, potentially introducing response bias. While sufficient data were available for statistical analyses, the survey was initially designed to include predefined progress and support indicators—some association analyses were secondary and some measures were not specifically designed with such comparisons in mind. In addition, association-based analyses do not allow causal interpretation.

The absence of a comparison group of doctoral researchers outside the pilot limits our ability to distinguish challenges specific to the three-year doctoral model from those more generally encountered during doctoral training. Moreover, the survey did not account for differences in doctoral researchers’ starting conditions, such as prior involvement in the research project, availability of preliminary data, or the stage of manuscript preparation at the start of the pilot. While the survey was conducted around or shortly after midterm for most doctoral researchers, it is possible that some doctoral researchers may not yet have reached midterm at the opening of the survey, for example because of parental leaves. Finally, as this is a midterm evaluation, it remains to be seen how closely the proportions reported here correspond to eventual thesis submission within the three-year funding period.

## Methods

### Ethical considerations

The survey was conducted as part of the monitoring of the iCANDOC doctoral education pilot. Participation was voluntary, and responses were collected without identifiers. Respondents were informed that their responses would be analyzed and communicated in aggregate form. Based on our assessment of the guidelines of the Finnish National Board on Research Integrity (TENK) [8], ethical review was not required for the analysis and publication of the survey results.

### Survey response processing

Categorical survey responses were summarized as counts and percentages, while Likert-scale responses were analyzed as ordinal variables and summarized by their response distributions. Denominators were defined according to the question and analysis being performed. Where relevant, missing or non-response categories were retained explicitly.

Likert-scale responses were coded from *−*2 (most negative response) to +2 (most positive response). Items relating to supervision were examined individually and were also averaged for each doctoral researcher to obtain a mean supervision experience score. Mean supervision experience scores below *−*0.2 were classified as negative, scores from *−*0.2 to 0.2 as neutral, and scores above 0.2 as positive.

Likert-scale items relating to iCANDOC activities and overall experience were likewise analyzed individually and were averaged for each doctoral researcher for the summary visualization in Figure 4. Thesis committee measures were analyzed separately. Perceived benefits of secondments for their research project or progress and employment were analyzed as separate variables.

### Cohort comparisons

Differences between cohort 1 and cohort 2 were assessed across the applicable closed-ended survey measures. Categorical variables were compared using Fisher’s exact test, while ordinal or quantitative variables were compared using Mann–Whitney U tests. For categorical variables with more than two response categories, the overall contingency table was tested.

In total, 45 cohort comparisons were performed, with all p-values corrected together using the Benjamini–Hochberg FDR procedure. Derived composite measures, such as the mean supervision experience score, were not included as additional cohort-comparison tests. *FDR <* 0.05 was considered significant, while 0.05 *≤* FDR *<* 0.15 was considered indicative of a trend.

### Associations across survey measures

Pairwise associations were assessed among nine measures representing doctoral progress and experience: self-reported progress, completion of credits, first/co-first-author publication output, supervision, perceived benefit of thesis committee meetings, perceived benefit of secondments for research/progress and employment, satisfaction with iCANDOC activities, and overall experience as an iCANDOC doctoral researcher.

Ordinal response categories were converted to numerical scores according to their natural ordering. First/co-first-author publication output was defined as the total number of published, submitted, and preprint original scientific studies reported by each respondent as first or co-first author. Supervision was represented by the mean score across the five supervision Likert items. All measures were oriented so that higher values represented greater progress or a more positive response.

Spearman rank correlations were calculated for all 36 unique pairs, with FDR correction applied across the 36 comparisons. Associations with FDR *<* 0.05 were considered significant. The analysis was repeated using 16 variables by considering the five supervision and three thesis committee Likert items separately and adding an ordinal first/co-first-author publication stage variable (none, submitted/preprint, or published), resulting in 120 pairwise comparisons.

As a sensitivity analysis, both cross-survey analyses were repeated using partial rank correlations for Likert-scale measures, adjusting for each respondent’s mean rating across the other attitudinal domains to account for a general tendency to provide consistently more positive or negative ratings.

### Additional statistical analyses

Additional targeted analyses were performed to examine specific associations between survey variables. Spearman rank correlation, Mann–Whitney U tests, and Fisher’s exact tests were used as appropriate (see individual analysis descriptions in Results). Where multiple hypotheses were tested, we corrected p-values using the Benjamini–Hochberg FDR procedure.

### Analysis of open-text responses

Open-text responses were reviewed manually and grouped into recurring, non-mutually exclusive themes. Where relevant, these themes were subsequently quantified. For example, reasons given for planned secondments no longer taking place were manually coded, and the proportion identifying time-related constraints was calculated among respondents whose planned secondment would not take place.

## Code availability

As the survey was conducted anonymously, we do not share the responses, as free text and connections of responses across survey themes per doctoral researcher could potentially make them identifiable. However, all code to reproduce the statistical analyses is provided as a Jupyter Notebook on GitHub https://github.com/kuijjerlab/midterm_survey.

## Additional information

## Acknowledgments

We would like to thank all iCANDOC doctoral researchers who completed the survey. In addition, we are grateful to all members of the iCANDOC Working Group who helped design the questionnaire. In particular, we thank iCANDOC Working Group Doctoral Researcher representatives Hanna Vesikukka and Manisai Vallapu for proofreading the manuscript. We also thank the iCANDOC Steering Board for helping define key principles for the survey’s implementation, including the decision to conduct the survey anonymously. Finally, we are grateful to the iCAN Flagship in Digital Precision Cancer Medicine and its executive officer Tomi Mäkelä for their efforts in establishing iCANDOC and support of the iCANDOC program.

## Author contributions

iCANDOC staff (PRK, MH, and MLK) designed the survey and analysis principles, together with the iCANDOC Working Group. MLK analyzed the data and drafted the initial manuscript. PRK and MH contributed to manuscript writing and revision. All iCANDOC staff reviewed and approved the final manuscript.

## Supplementary Figures

**Supplementary Figure S1:**
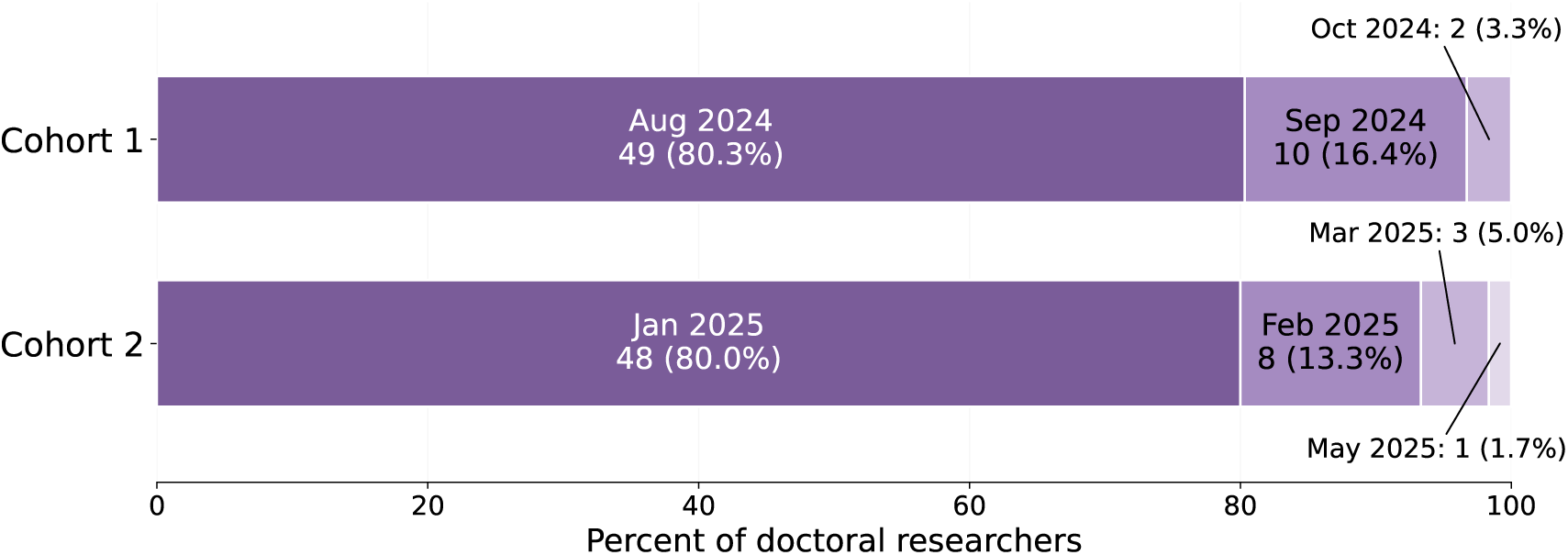
Distribution of contract start months of all 121 iCANDOC doctoral researchers who were enrolled in the program on August 31, 2026, the date that the survey was sent out to the second cohort of doctoral researchers. Contract start dates are separated in the figure by these two cohorts.

**Supplementary Figure S2:**
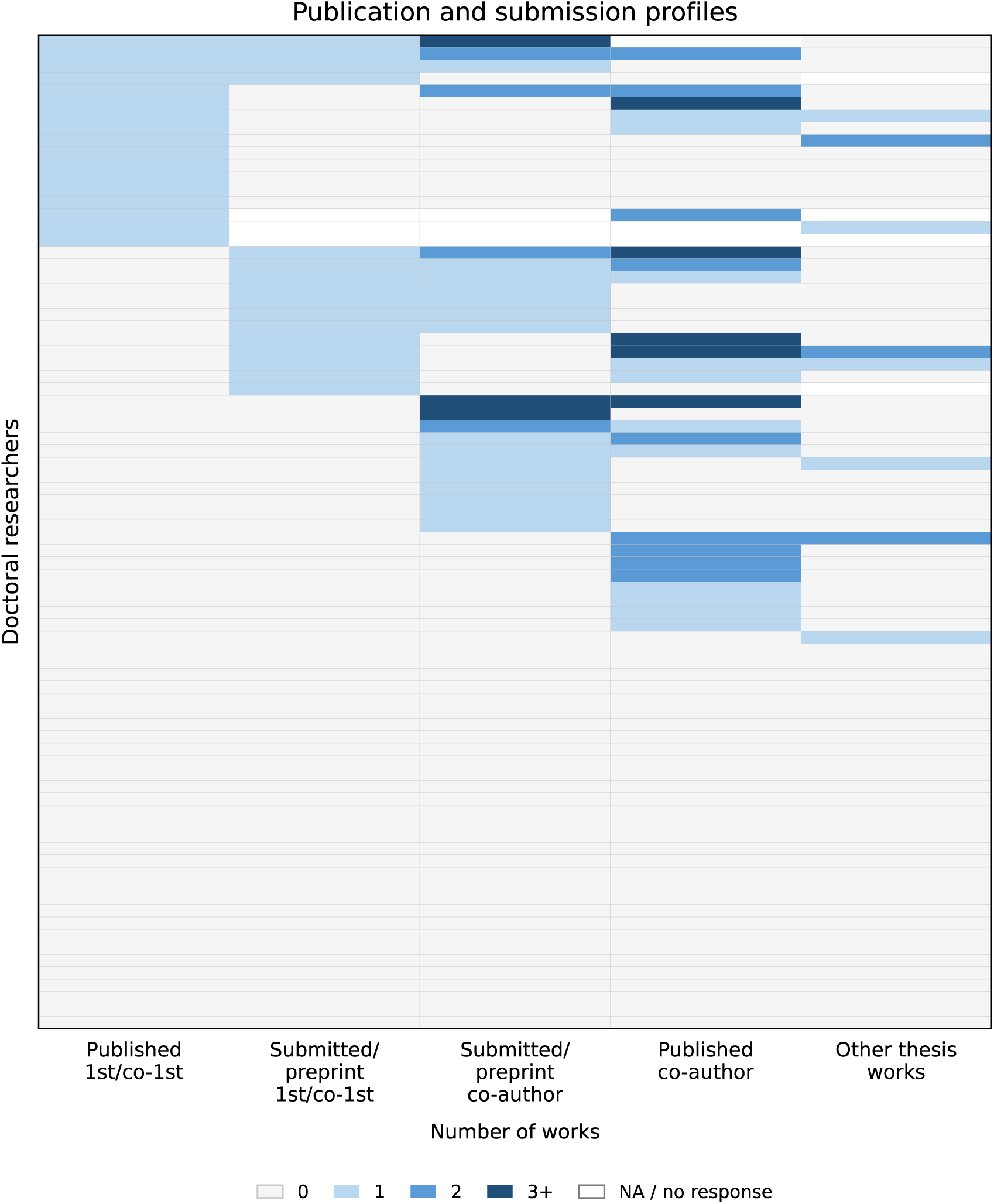
Publication and submission profiles of individual doctoral researchers who responded to the survey. Each row represents one doctoral researcher. Columns show the number of original scientific studies to be included in the thesis, separated by authorship and publication status, together with other non-original scientific works to be included in the thesis. Rows are ordered according to the doctoral researcher’s “highest” level of publication, which we defined from published first/co-first-author work to no publication or submission. Colors indicate the number of works in each category.

**Supplementary Figure S3:**
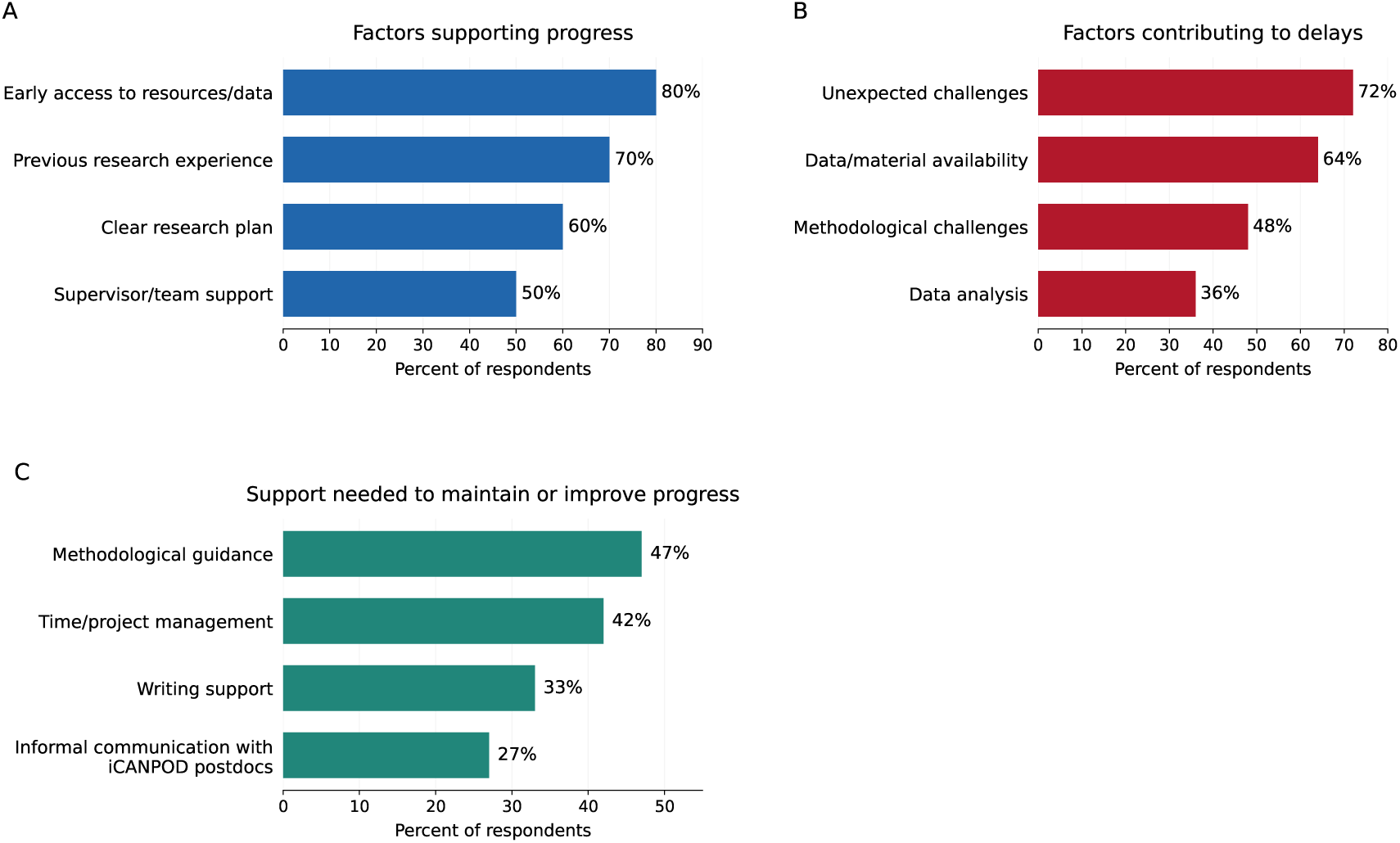
Top four factors A) supporting progress and B) contributing to delays. C) Support needed to maintain or improve progress. Abbreviated descriptions are used. The factors are described in more detail in the main text.

**Supplementary Figure S4:**
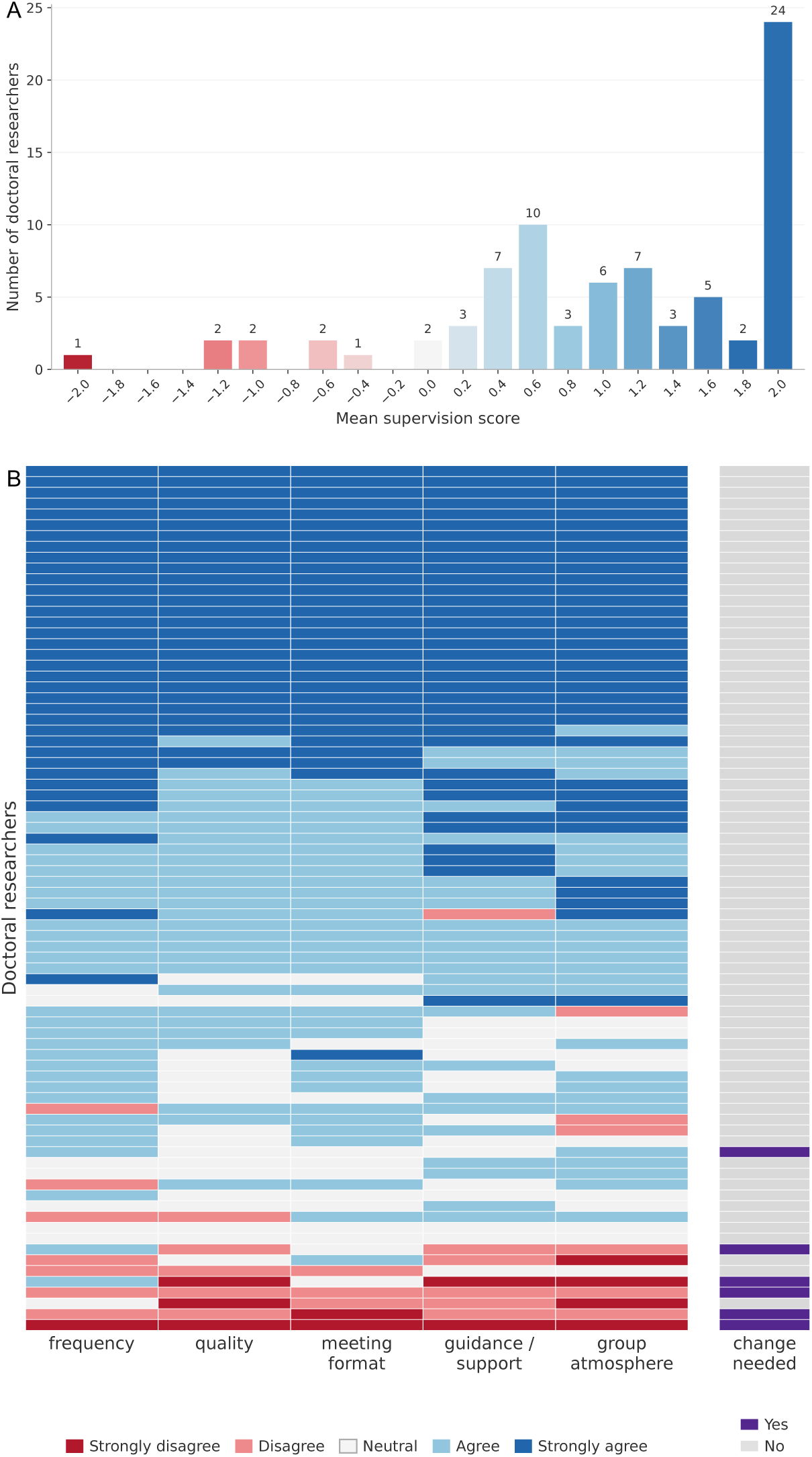
A) Distribution of mean supervision experience scores across respondents (see Methods). Bars show the number of doctoral researchers at each observed mean score, with colors corresponding to the score scale used in Figure 4. B) Respondents’ experiences of supervision. Each row represents one doctoral researcher. Responses reflect respondents’ perceptions of their supervision and are shown for the frequency, quality, and format of supervision meetings, whether the respondent felt they received adequate guidance and support from their supervisor(s), and the atmosphere and collaboration within the research group, together with information on whether a change in the supervision plan was considered necessary. Rows are ordered from lower to higher mean supervision experience score across the five Likert-scale items.

**Supplementary Figure S5:**
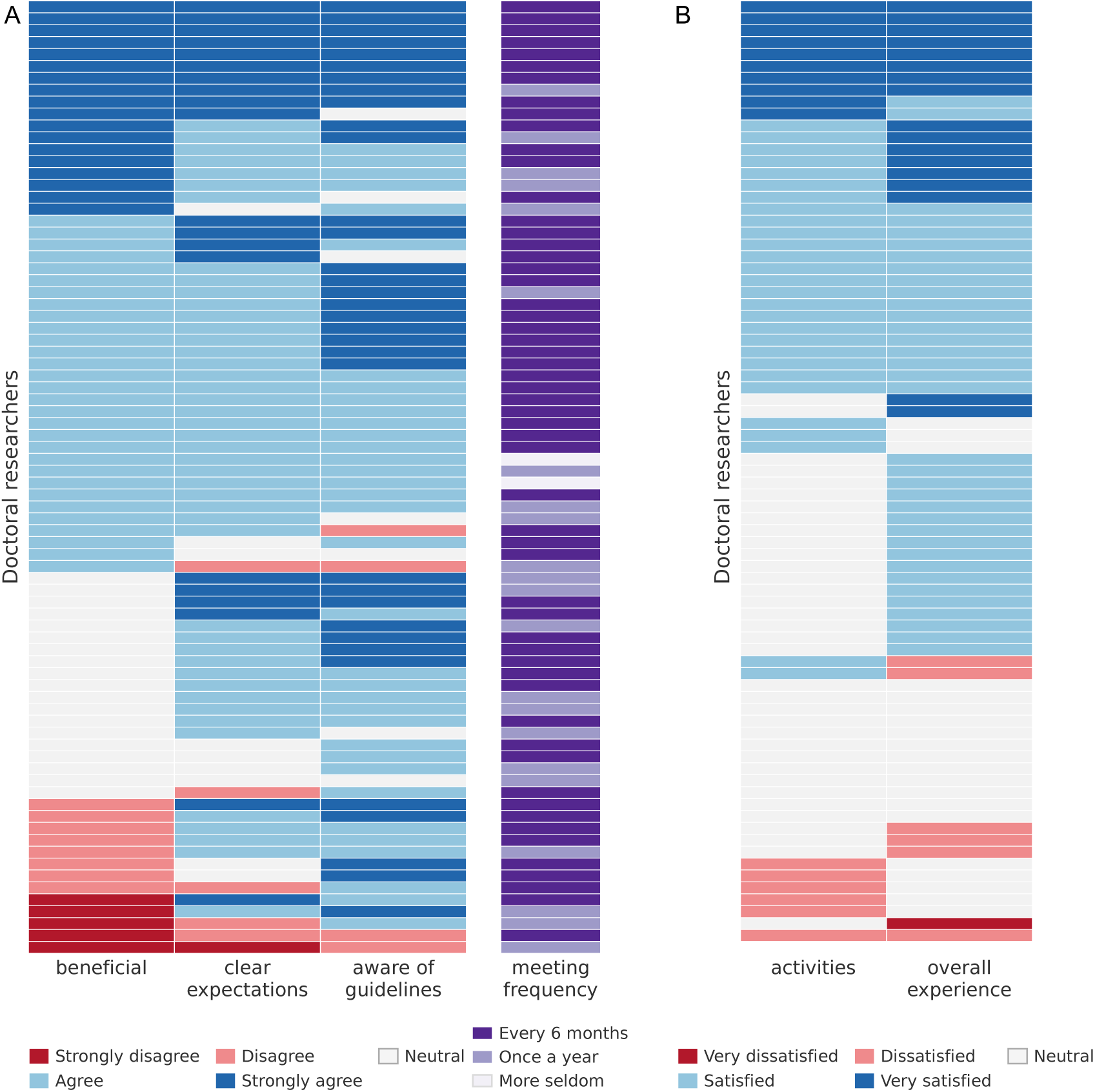
A) Thesis committee meeting practices and experiences. Each row represents one doctoral researcher. Responses are shown for the perceived benefit of thesis committee meetings, clarity of expectations, awareness of iCANDOC guidelines, and meeting frequency. Rows are ordered first by perceived benefit of the meetings, followed by clarity of expectations and awareness of the guidelines. B) Satisfaction with iCANDOC activities and overall experience in the iCANDOC program. Each row represents one doctoral researcher. Responses are shown separately for satisfaction with iCANDOC activities and overall experience as an iCANDOC doctoral researcher.

**Supplementary Figure S6:**
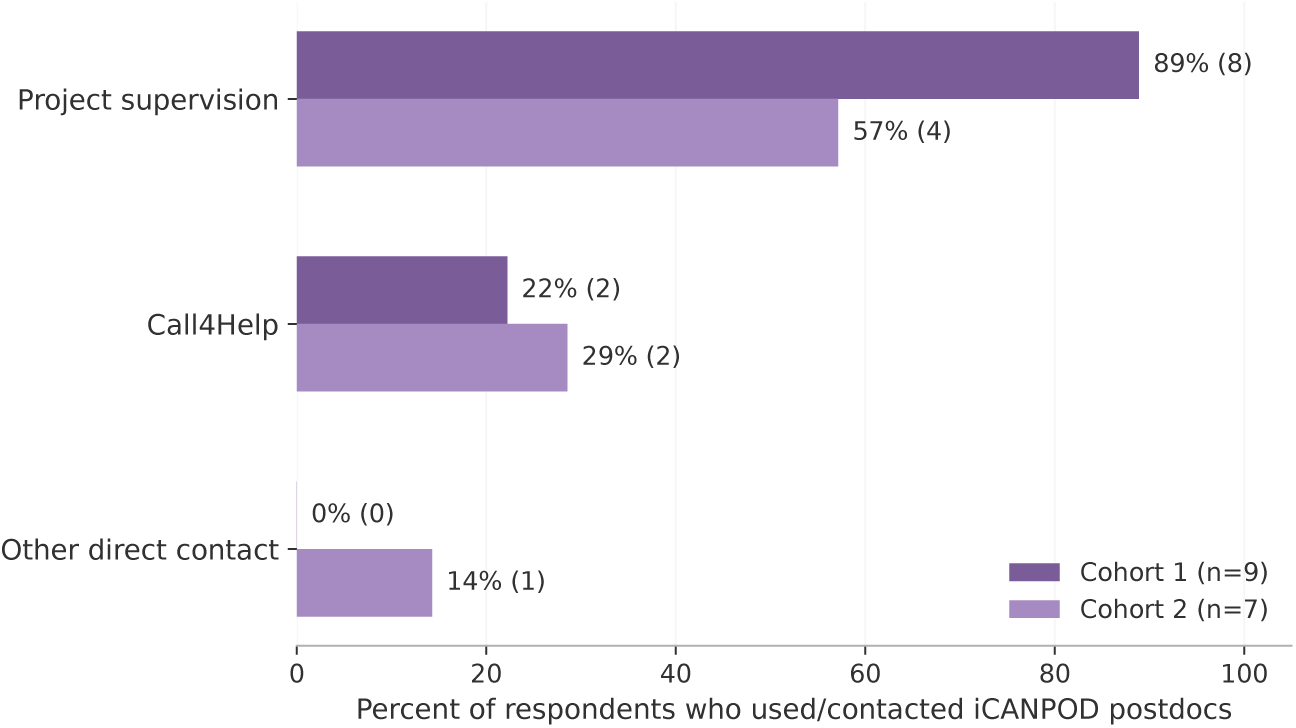
Types of iCANPOD postdoctoral support used by respondents in the two cohorts. Bars show the percentage and number of respondents who had used project supervision, Call4Help, or other direct contact with iCANPOD postdoctoral researchers. Multiple selections were possible. Note that these responses do not indicate whether the respondents had an iCANPOD postdoc in their group.

**Supplementary Figure S7:**
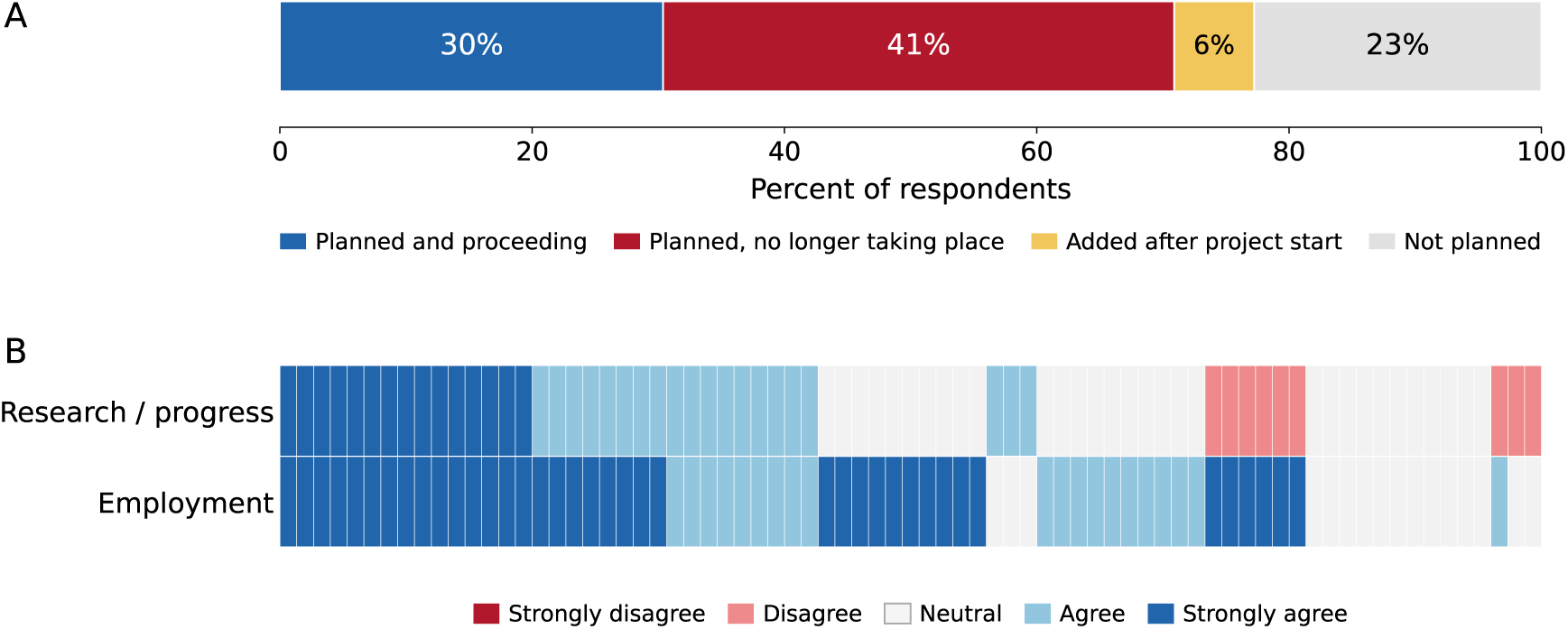
Secondment plans and perceived benefits. A) Secondment status among respondents. B) Perceived benefits of secondments for research or doctoral progress and for employment after graduation.

**Supplementary Figure S8:**
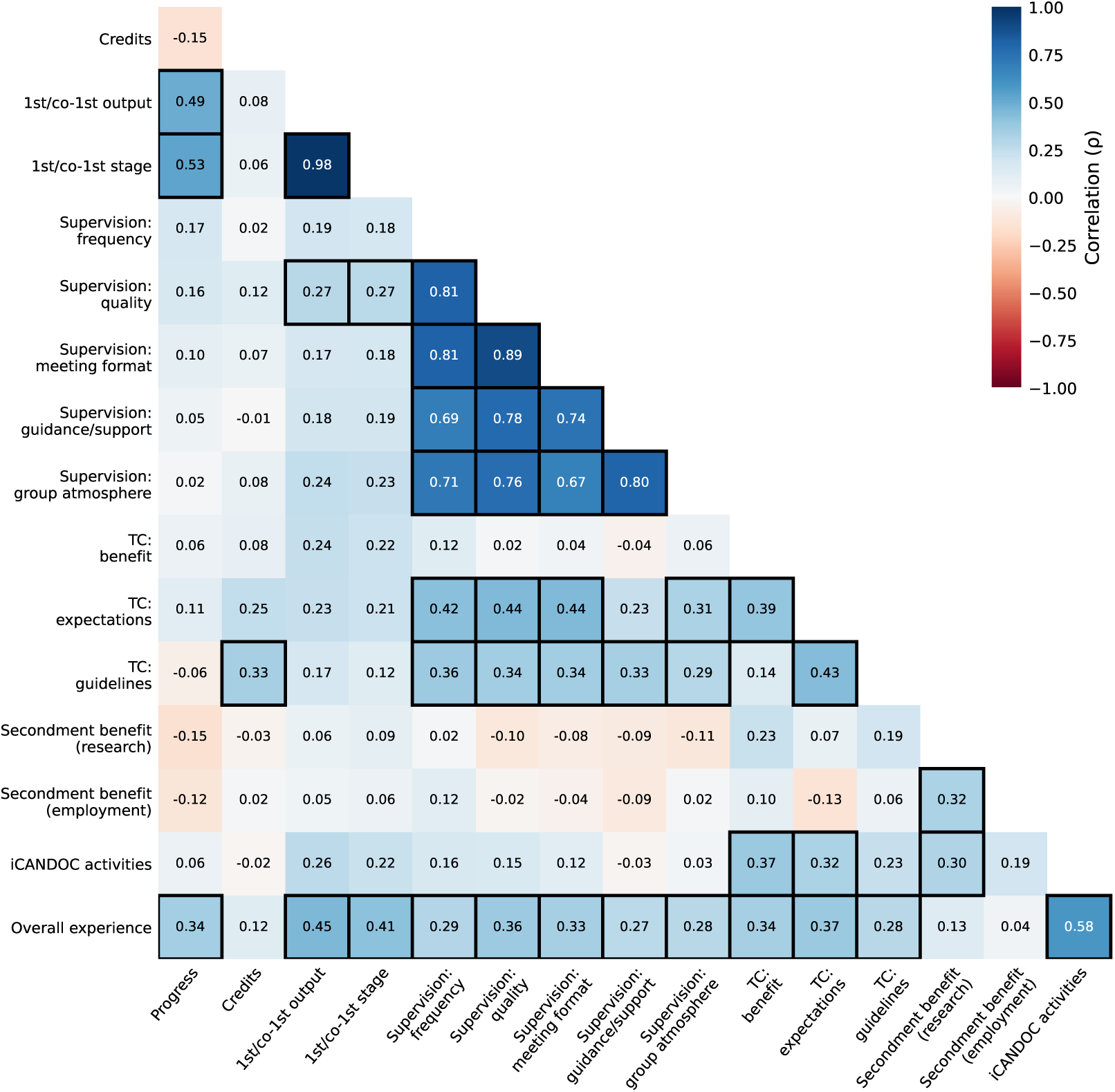
Associations across 16 survey measures. Values indicate correlation coefficients. Black outlines indicate significant associations (*FDR <* 0.05). For more information, see Methods.

## Supplementary File 1

The midterm questionnaire that was sent out to the doctoral researchers is provided below.

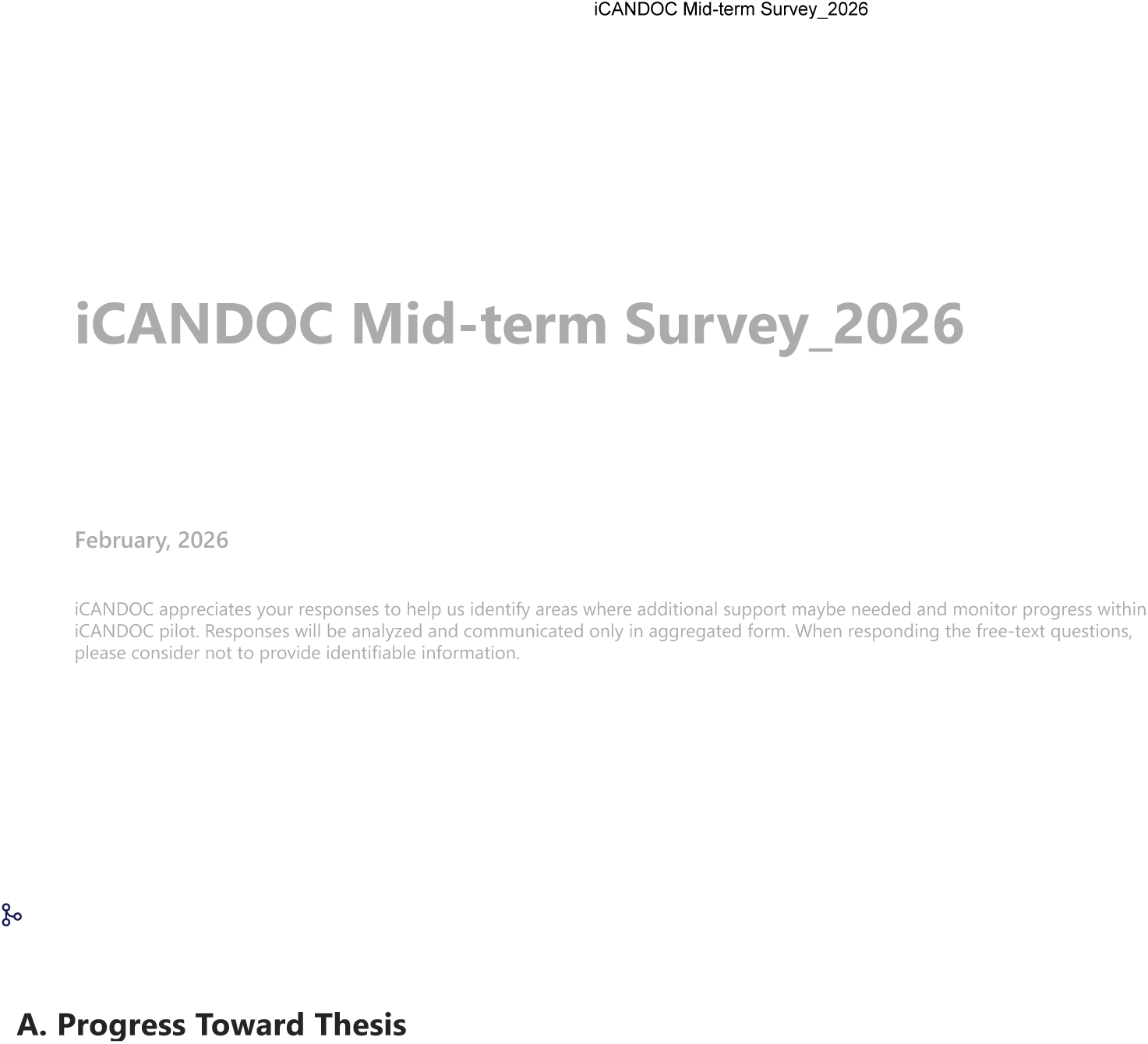

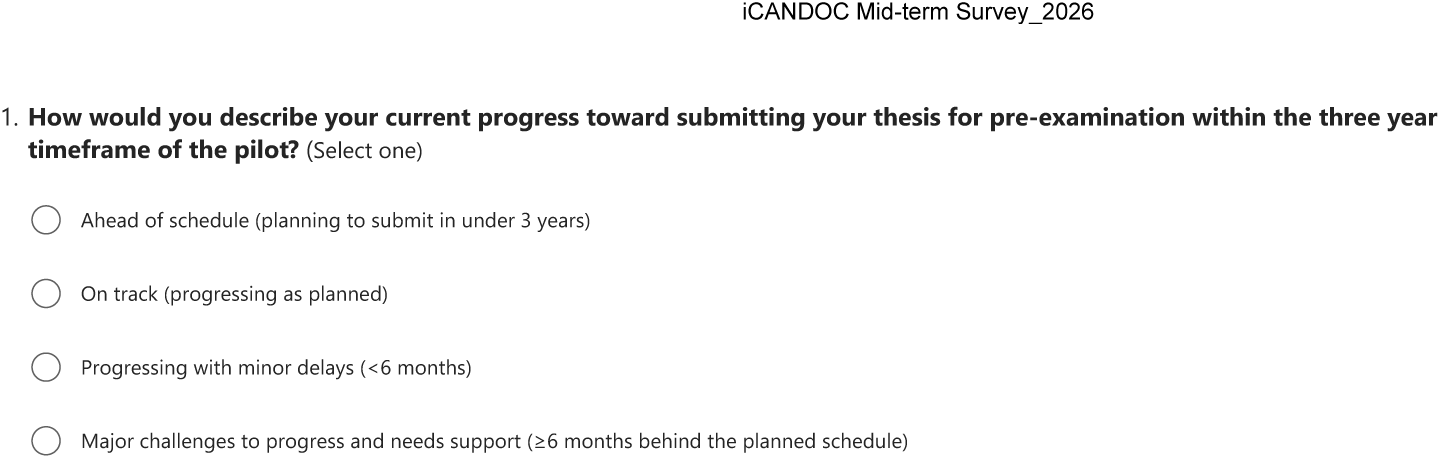

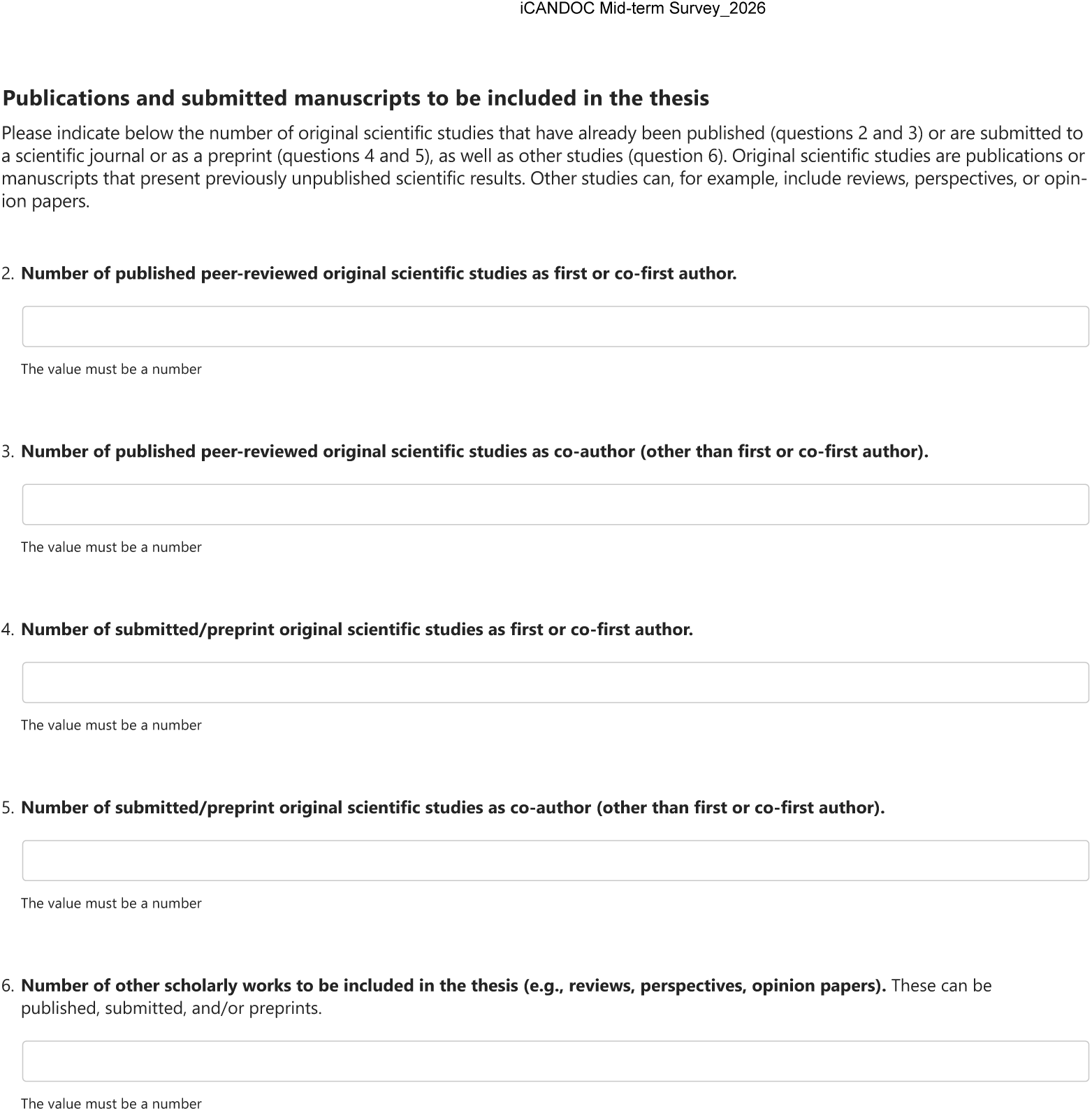

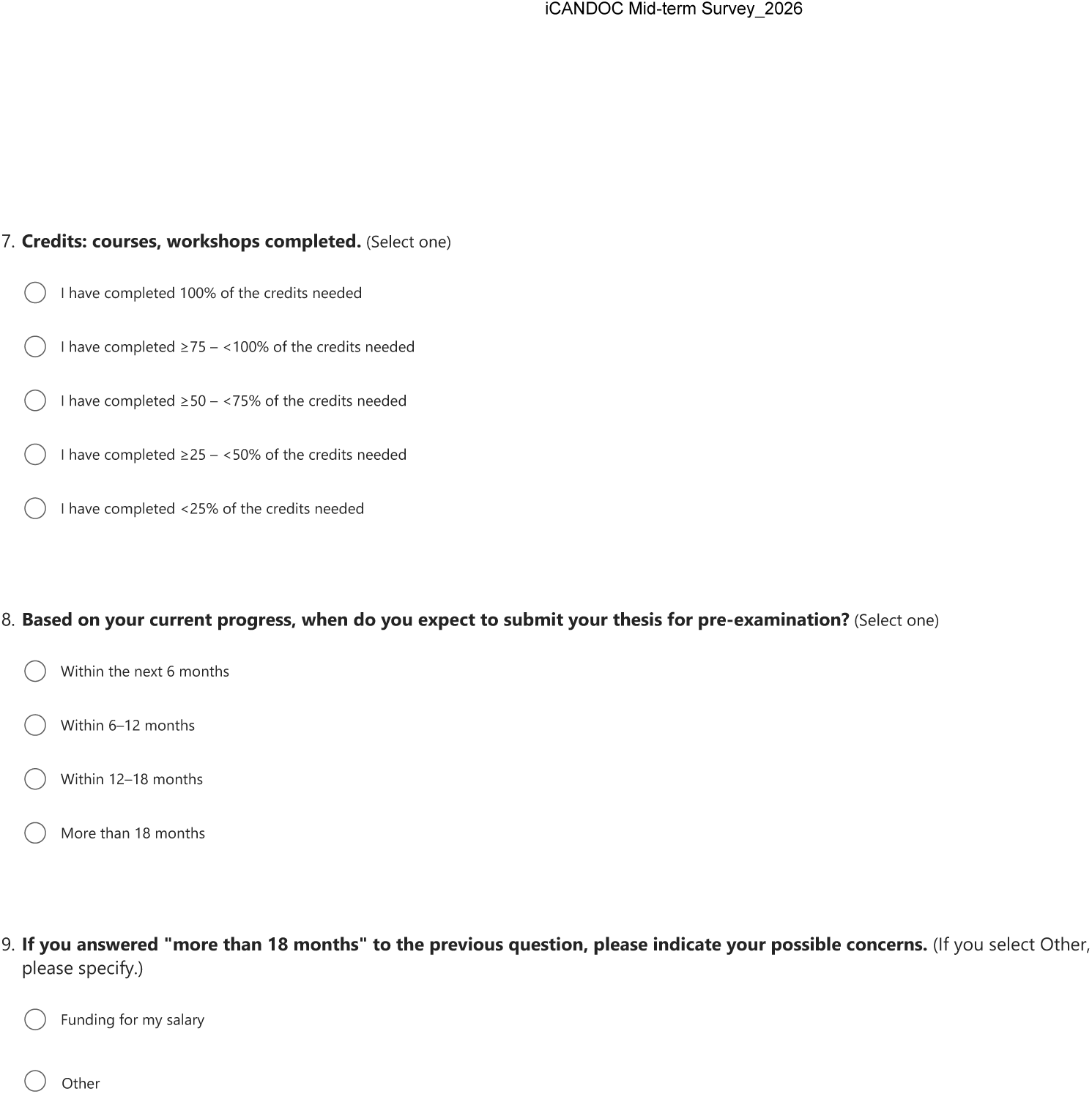

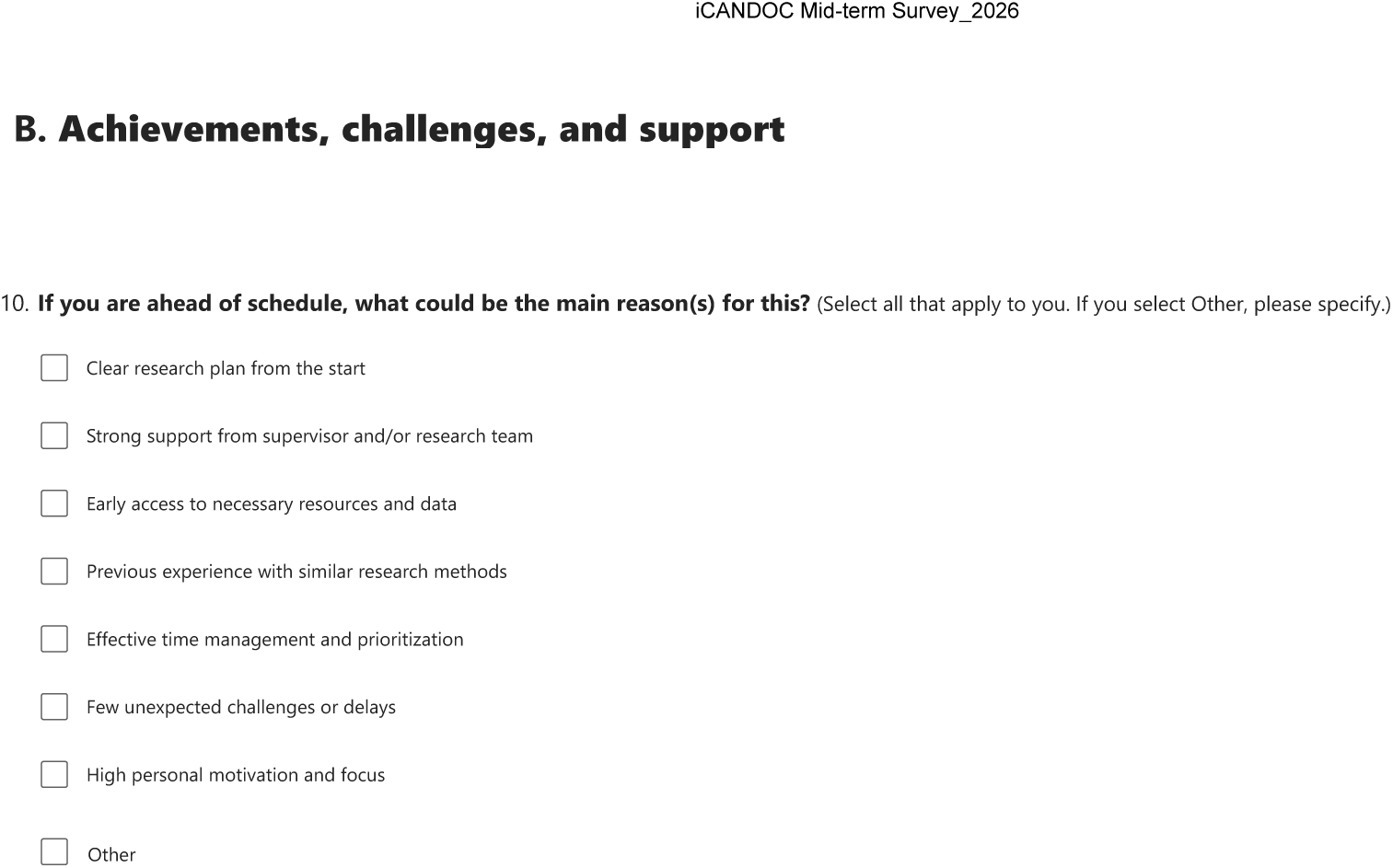

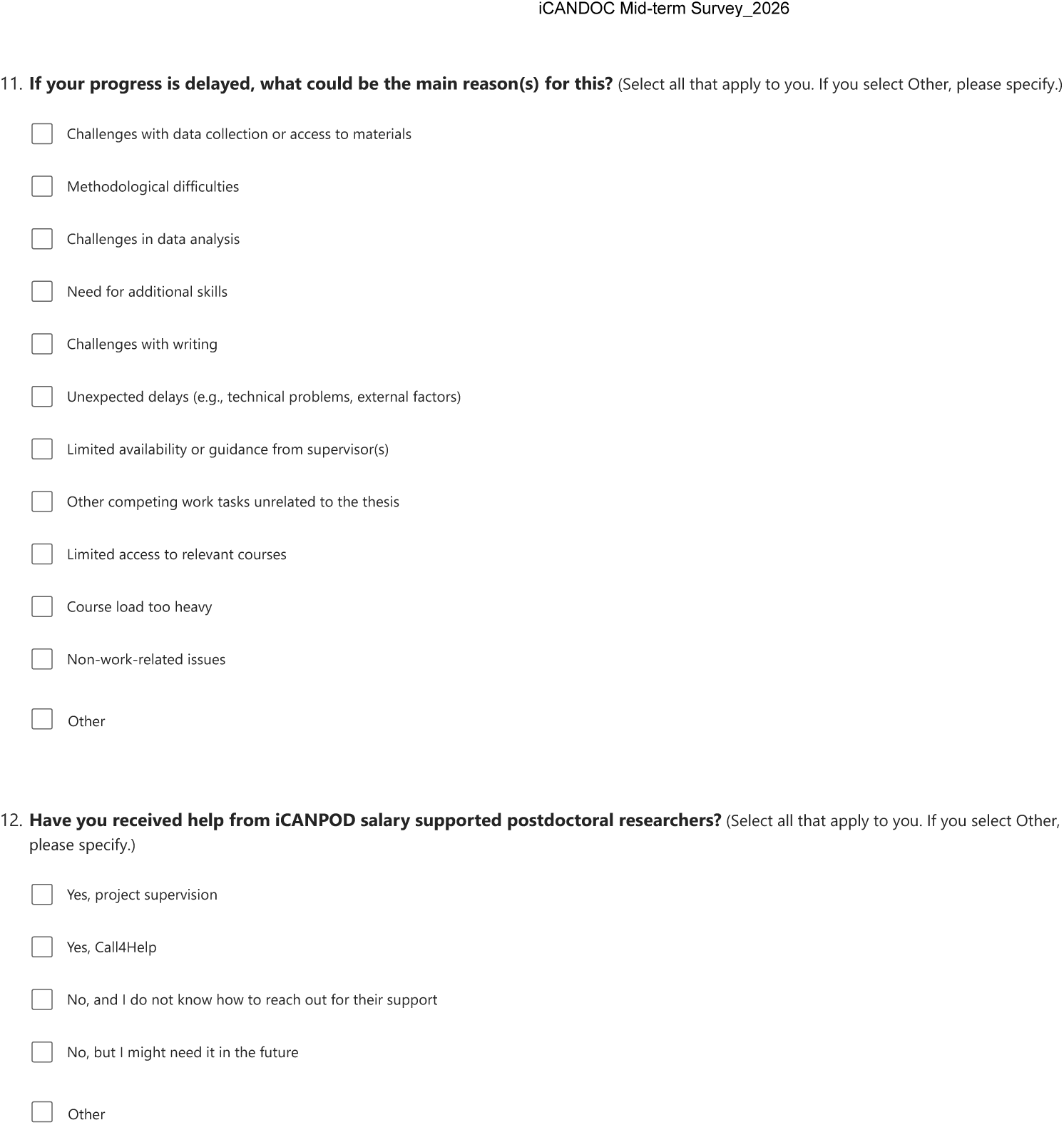

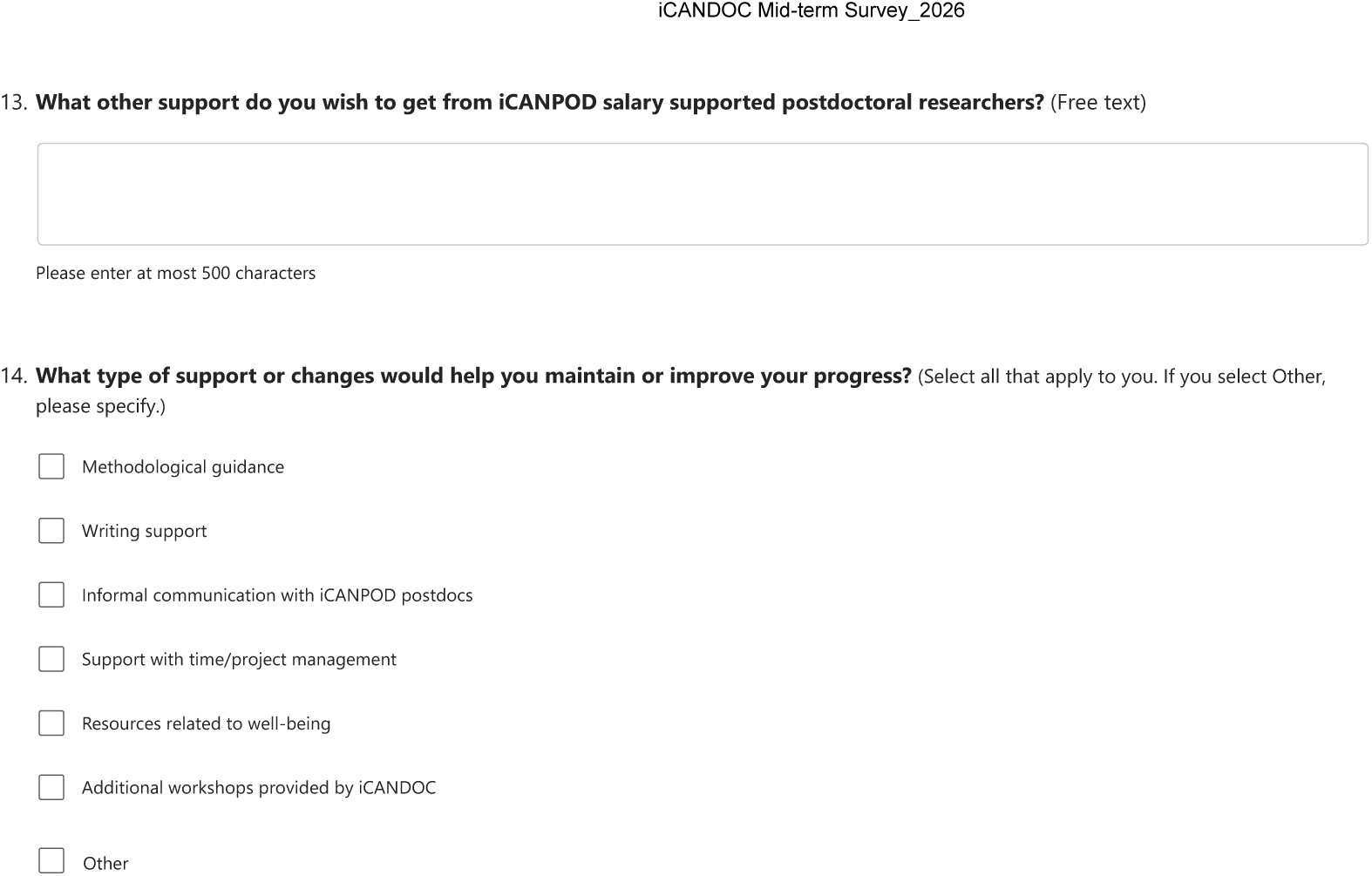

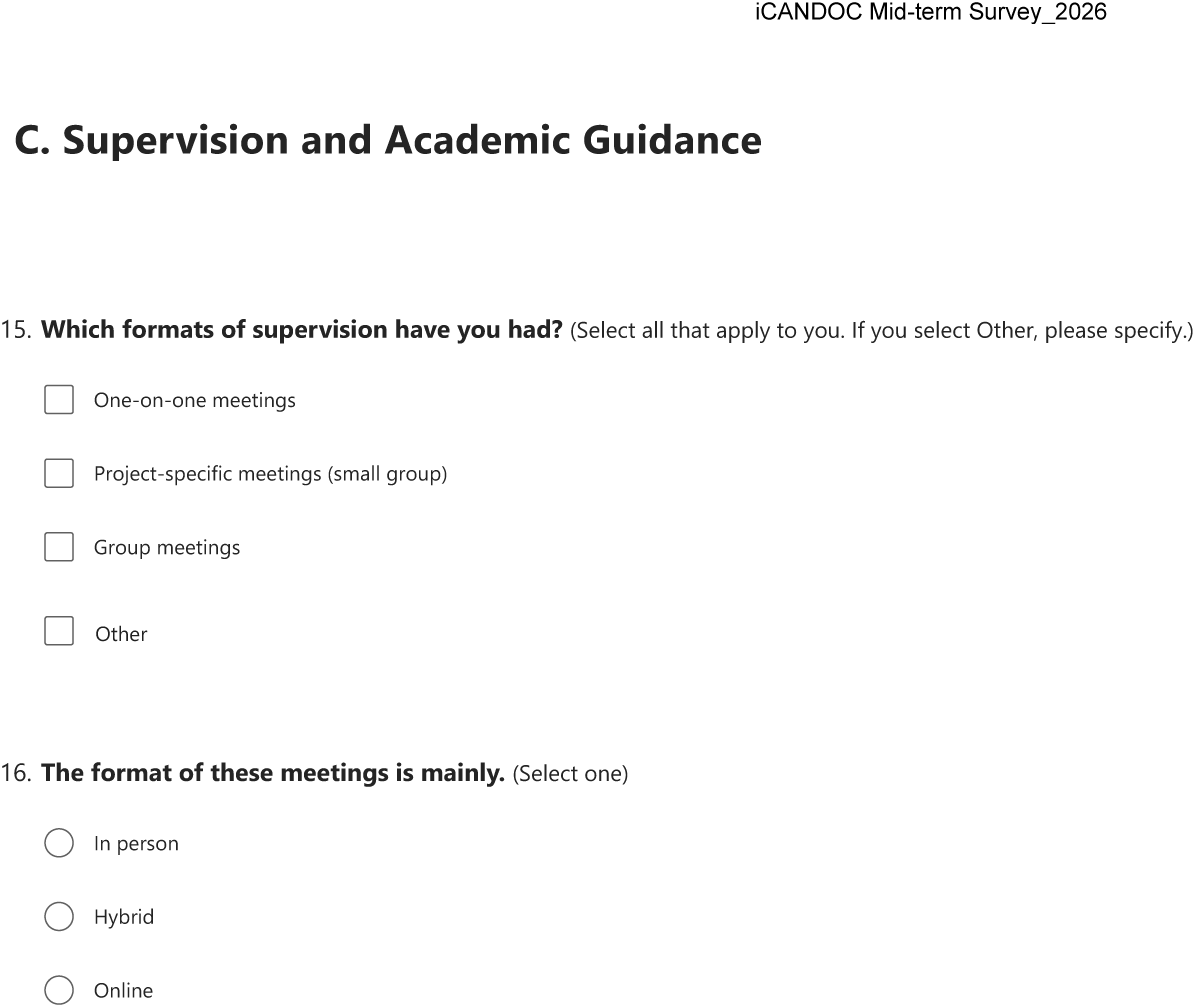

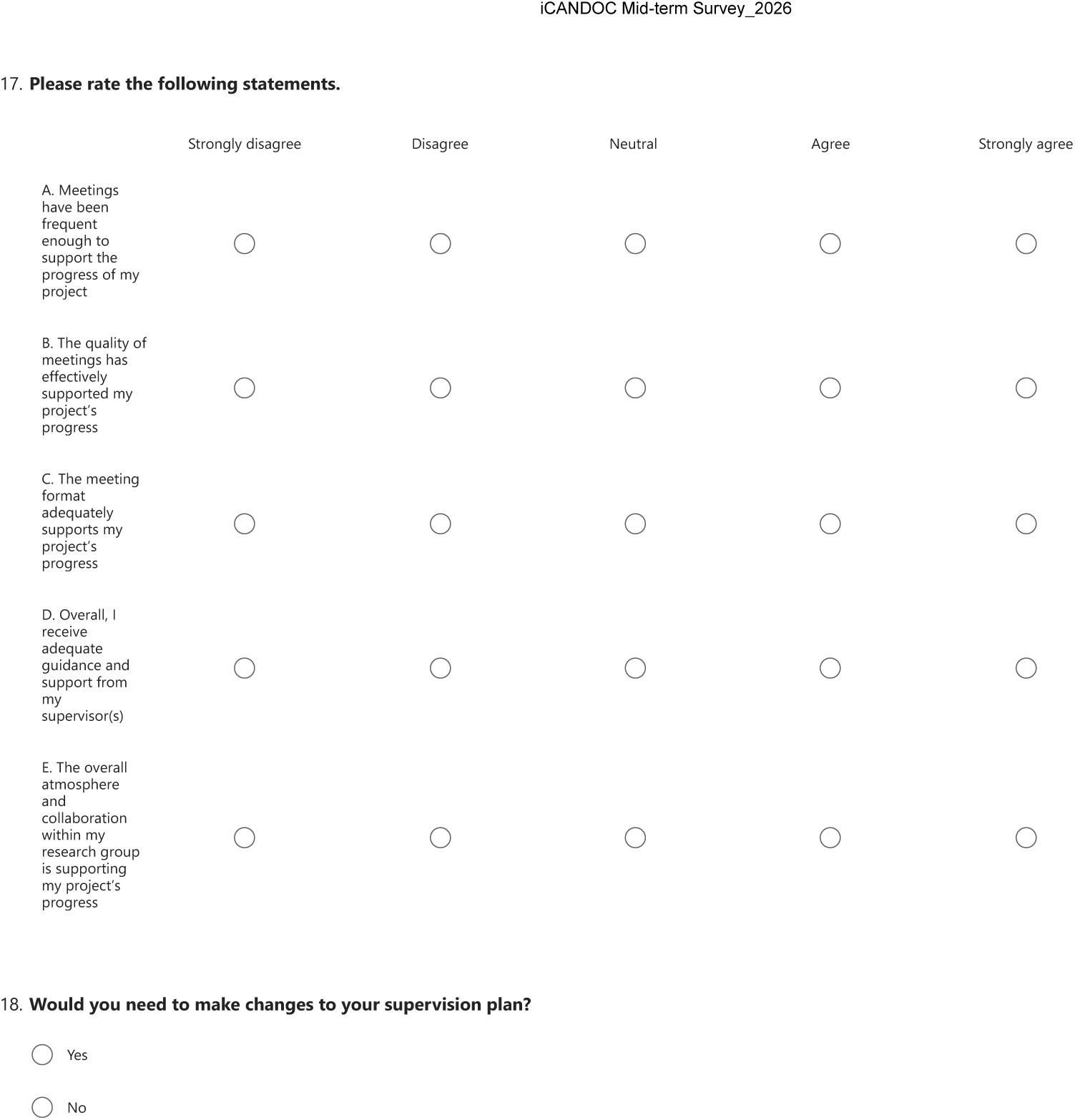

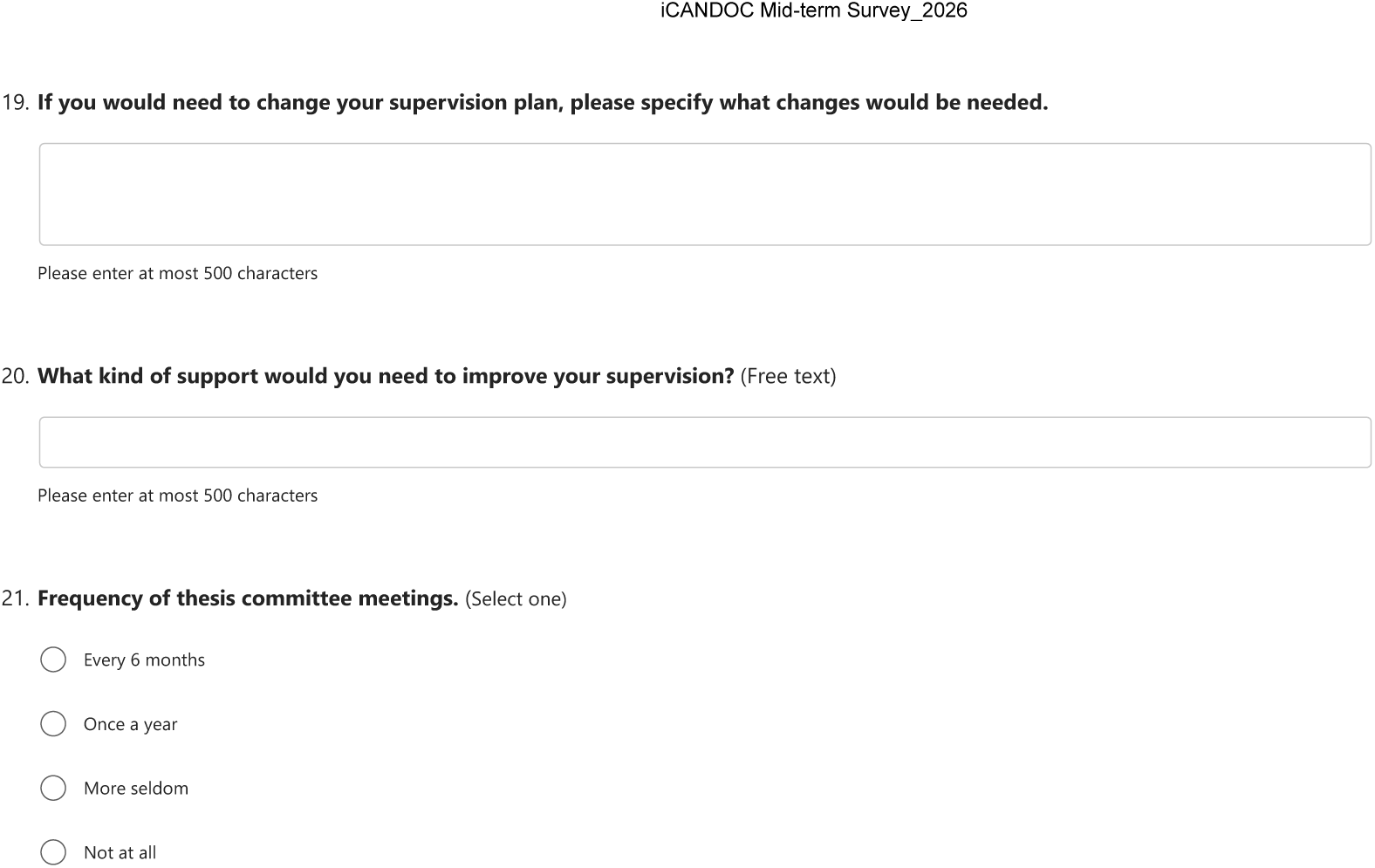

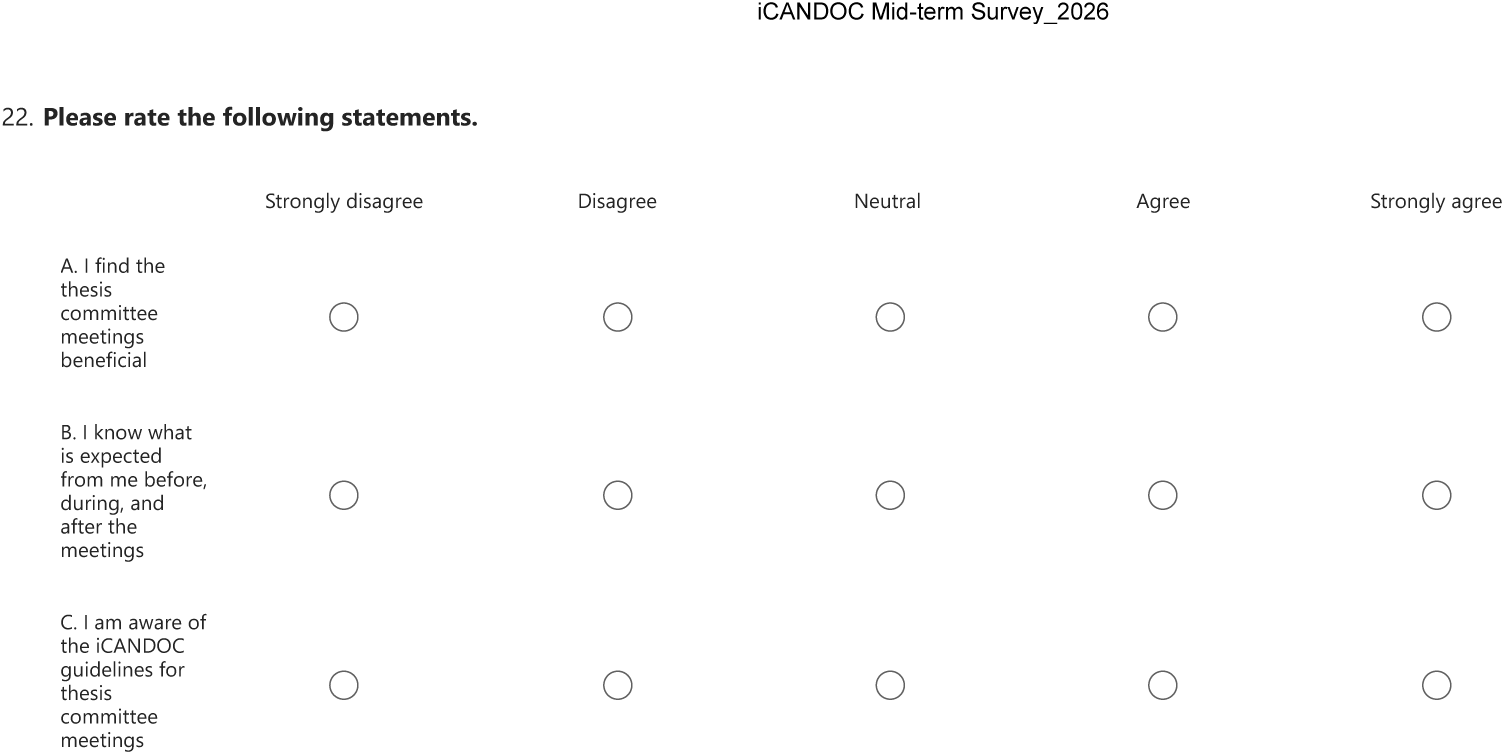

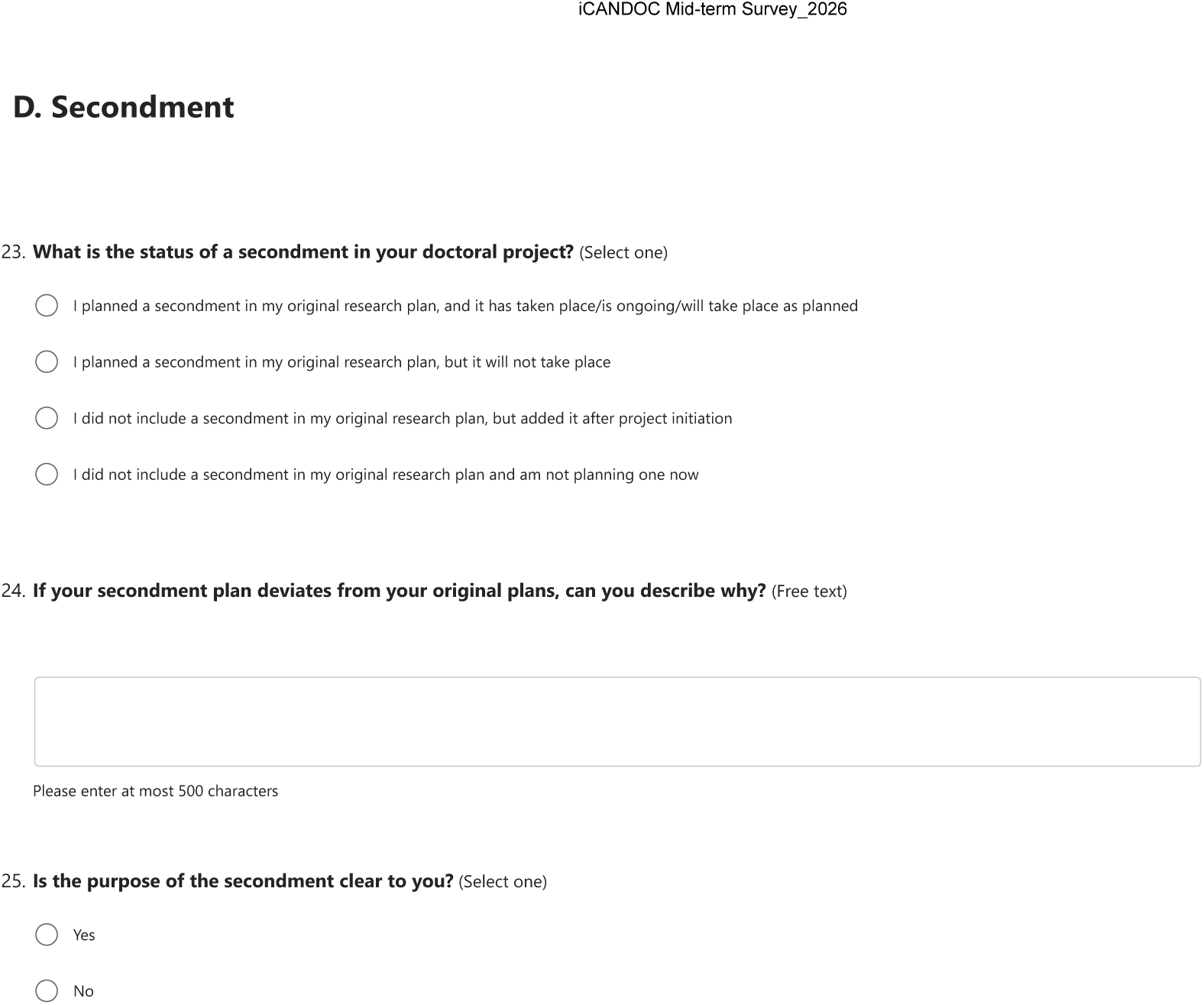

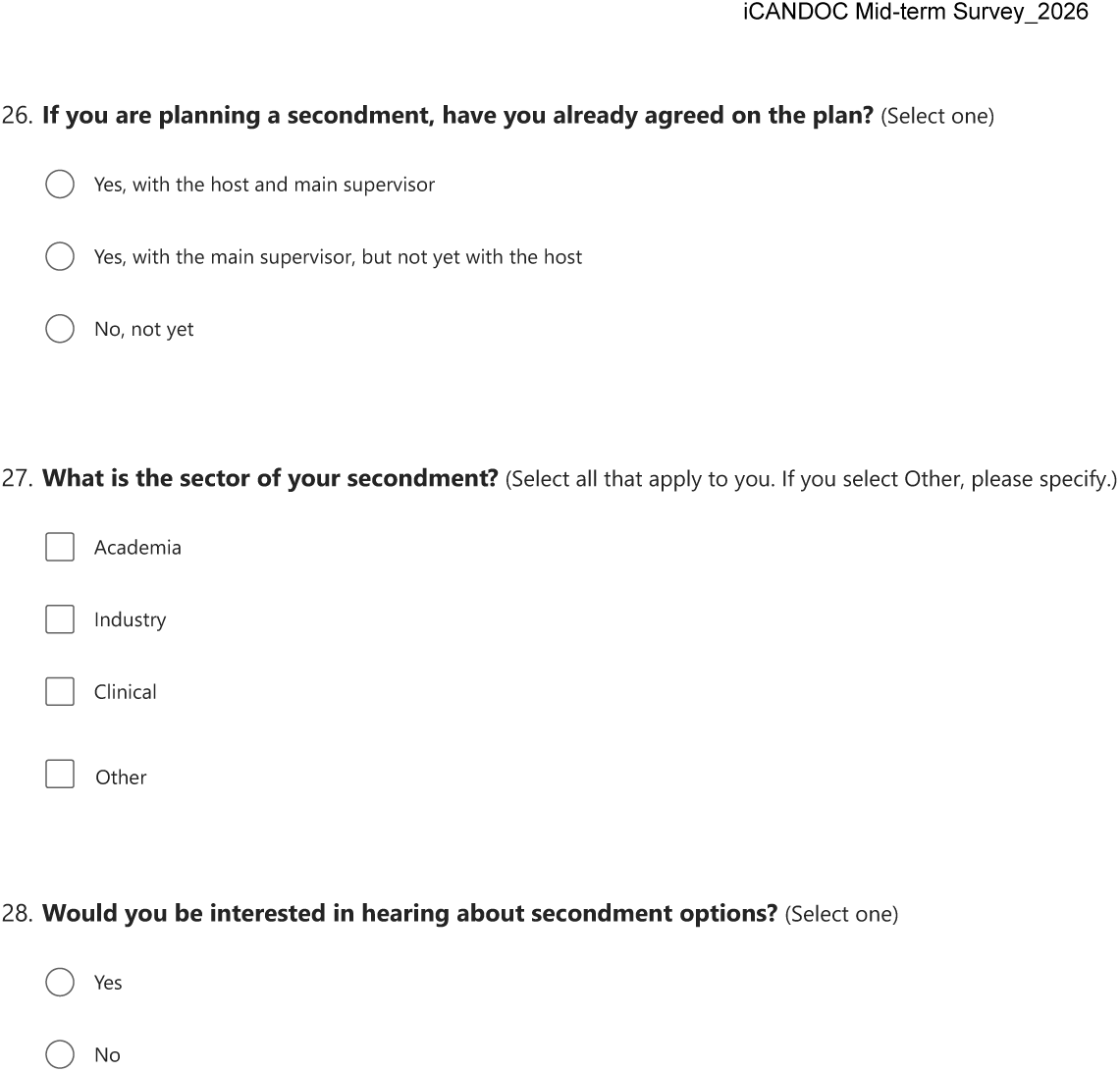

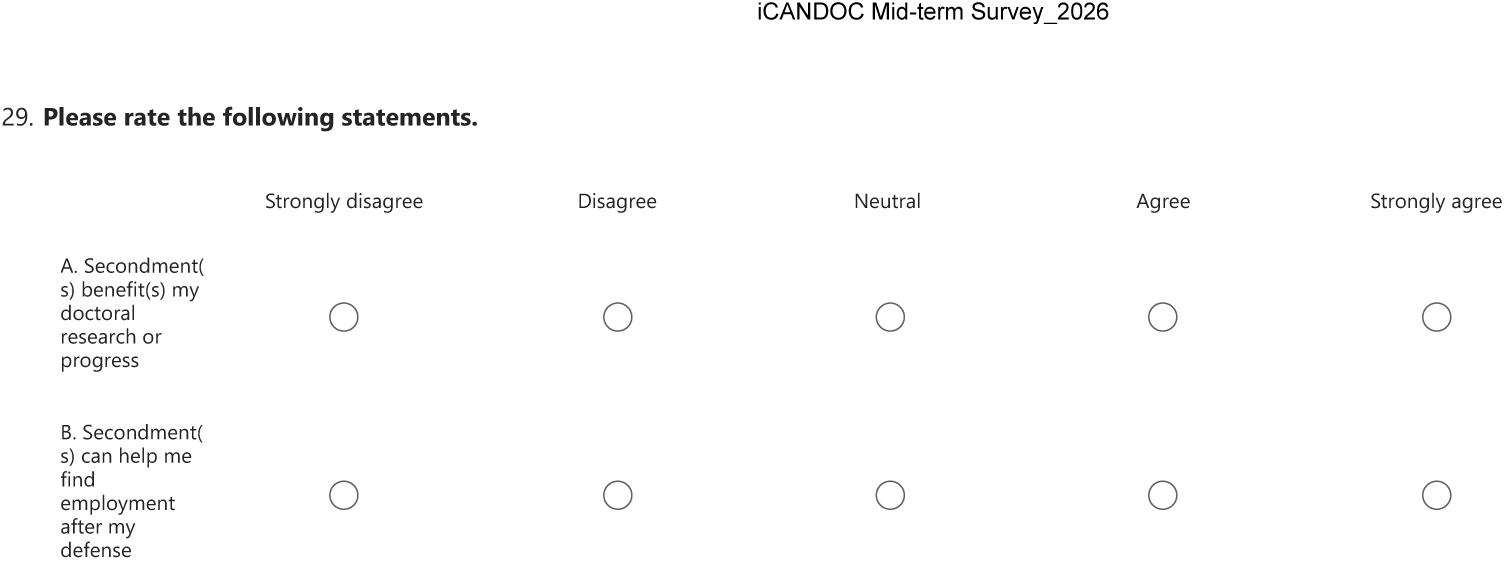

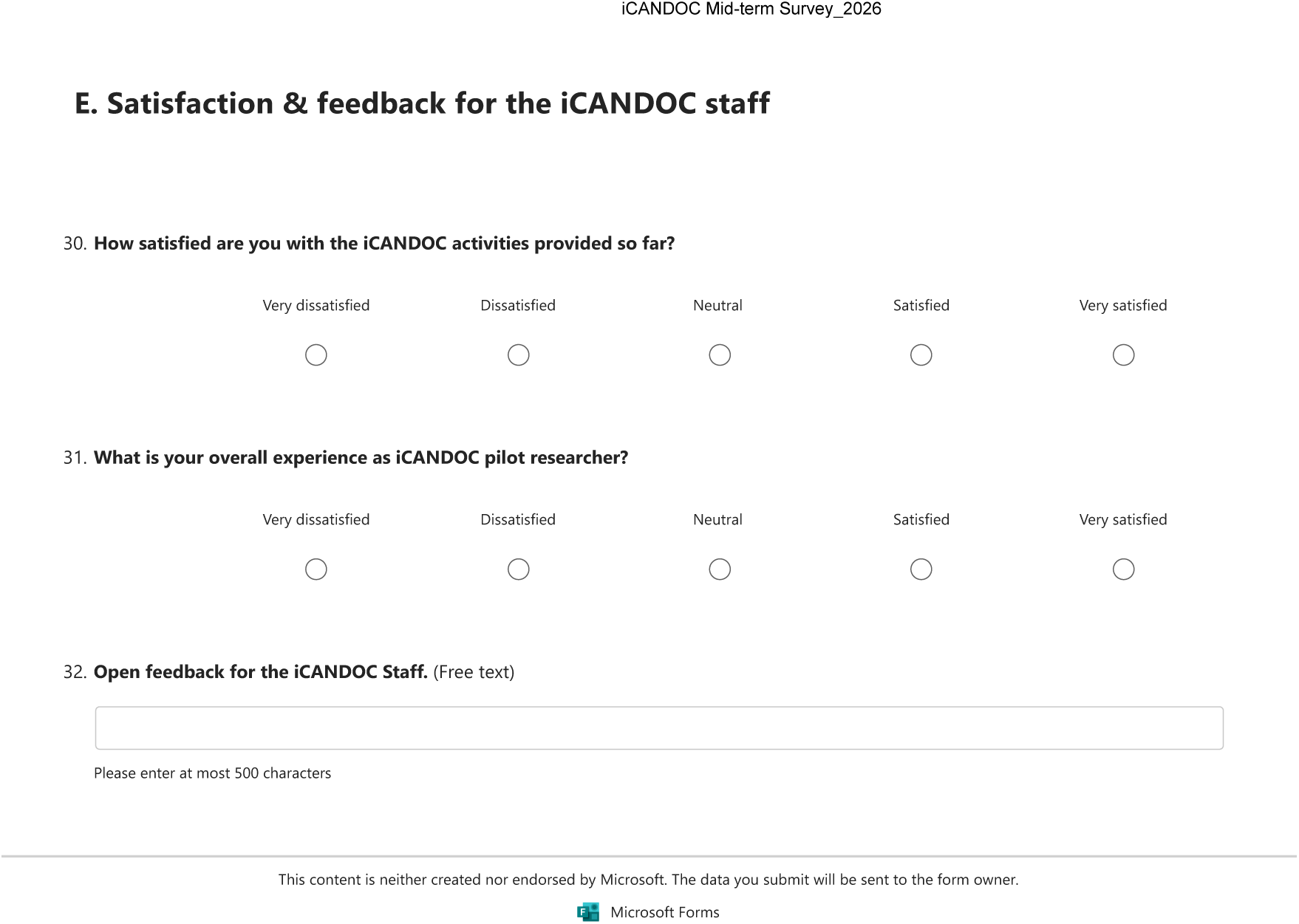

## References

[1] Ministry of Education and Culture, Finland. Pilot projects for doctoral programmes. Available at: https://okm.fi/en/pilot-projects-for-doctoral-programmes. Accessed 9 Nov 2026.

[2] University of Helsinki. Structure and criteria of doctoral theses. Available at: https://studies.helsinki.fi/instructions/article/structure-and-criteria-doctoral-theses. Accessed 9 Nov 2026.

[3] iCAN. Available at: https://ican.fi/. Accessed 9 Nov 2026.

[4] University of Helsinki. Application Statistics: Doctoral Education Pilot. Available at: https://www.helsinki.fi/en/research/doctoral-school/doctoral-education-pilot/application-statistics. Accessed 9 Nov 2026.

[5] Haila, K., Karinen, R., Kaihovaara, A., Eronen, A., & Haapakorpi, A. (2016). Miten tohtorit työllistyvät. Opetusja kulttuuriministeriön julkaisuja 2016:3. Helsinki: Opetusja kulttuuriministeriö. https://urn.fi/URN:ISBN:978-952-263-388-0

[6] Holopainen, H. (2023). Tohtorit työelämässä: *Tilastokatsaus* 2023. Sivistystyönantajat. https://www.sivista.fi/wp-content/uploads/2023/09/Tilastokatsaus-tohtoreihin-2023-2.pdf

[7] Kivistö, J., Lilja, E., Kosonen, J., Muhonen, R., Pekkola, E., Siekkinen, T., Tirronen, J., Virtanen, A., Virtanen, M., & Matikainen, M. (2026). Kansallisen tohtorikoulutuspilotin seurannan ja arvioinnin tutkimushanke: 2. edistymisraportti. Tampereen yliopisto. https://urn.fi/URN:ISBN:978-952-03-4503-7.

[8] Finnish National Board on Research Integrity (TENK). (2019). The ethical principles of research with human participants and ethical review in the human sciences in Finland. Publications of the Finnish National Board on Research Integrity 3/2019. https://tenk.fi/en/advice-and-materials/guidelines-ethical-review-human-sciences.

